# Electroactive Pathway Activation by Zero-Valent Iron Promotes Syntrophic Acetate Oxidation and DIET in Low-Temperature Anaerobic Digestion

**DOI:** 10.64898/2026.11.27.769773

**Authors:** Chenxiao Liu, Patrick Lypaczewski, Ju-Ling Liu, Jiannis Ragoussis, B. Jesse Shapiro, Dominic Frigon

## Abstract

Anaerobic digestion (AD) is a cornerstone process for carbon cycling and bioenergy recovery, yet its efficiency under low-temperature conditions is constrained by limited microbial activity and unfavorable energetics, particularly during syntrophic metabolism. Direct interspecies electron transfer (DIET), facilitated by conductive materials and electroactive extracellular structures, offers an avenue to optimize the process beyond what is possible with only the classical chemical-mediated syntrophy. However, the way DIET structures the ecophysiology of microbes in complex microbial communities remains poorly understood. In this study, we examined how zero-valent iron (ZVI) and its non-conductive control silica-coated ZVI (ZVI@SiO_2_) influence microbial community composition, syntrophic activity, and possible electron transfer mechanisms in anaerobic systems. Through integrated metagenomic and metatranscriptomic analyses, we identified key functional pathways involved in the oxidation by bacteria of acetate, propionate, and butyrate, as well as methanogenesis metabolisms among archaeal populations. Transcripts involved in syntrophic acetate oxidation (SAO) pathways were significantly enriched on the ZVI particle surface. Additionally, higher expression of multiheme c-type cytochromes (MHCs) was observed accompanied by upregulation of System II cytochrome biogenesis and other DIET-associated transcripts. Odds ratio revealed that SAO and MHCs co-occurred within the same metagenome-assembled genomes (MAGs), supporting the existence of a potential SAO-MHCs electron transfer pathway specifically active on the ZVI surface. This pathway likely facilitated DIET and enhanced methane production under cold and energy-limited conditions.

## 1 Introduction

Anaerobic digestion is a key microbial process in carbon cycling and bioenergy recovery that involves a diverse consortium of microorganisms working synergistically to degrade complex organic matter into methane-rich biogas[1]. This multi-stage process involves hydrolysis, acidogenesis, acetogenesis, and methanogenesis. At the typical 35 °C, the rate of waste activated sludge digesters is limited at the stage of hydrolysis[2]. Previous studies showed that, after treatment of the sludge with ozone, the operation temperature of the digester could be reduced to 20 °C while keeping the same 20-day solids retention time (SRT)[3]. However, in these conditions, the rate limitation transferred to the latter two stages[4] because they rely heavily on syntrophic metabolism, where bacteria and methanogenic archaea cooperate to overcome thermodynamic barriers during the oxidation of short-chain fatty acids (SCFAs) such as acetate, propionate, and butyrate[5, 6]. This cooperation is particularly vital under energy-limited conditions, including low temperatures, where reduced enzymatic activity and unfavorable thermodynamics hinder microbial growth and substrate turnover[7, 8].

In our previous work, ZVI significantly enhanced methane production, acetate degradation and methanogenic activity in psychrophilic anaerobic digestion, primarily through the promotion of particle-associated syntrophic partnerships and potential DIET mechanisms[9]. However, critical questions remain regarding the molecular and metabolic basis of these enhancements. Specifically, it is unclear how ZVI shapes the functional gene expression underlying syntrophic acetate oxidation, electron transfer, and methanogenesis.

To support electron transfer in syntrophic partnerships, microbes have traditionally relied on diffusible intermediates such as acetate, hydrogen and formate. However, emerging evidence shows that some microbial communities can engage in direct interspecies electron transfer (DIET), a mechanism by which electrons are exchanged through conductive extracellular structures or conductive materials, bypassing the need for diffusible chemical intermediates[10–13]. DIET may enhance syntrophic metabolism under challenging environmental conditions. In potential DIET-enabled systems, syntrophic acetogens remain indispensable, but their electron transfer routes could shift to physical conduits such as electroactive pili (e-pili) and multiheme c-type cytochromes (MHCs) solely or together with conductive material[14–16]. Electroactive pili enables electron transfer between cells or to conductive surfaces[17]. The aromatic-rich pilin with overlapping π-π orbitals of aromatic amino acids confer a metallic-like conductivity to deliver the electron[18, 19]. MHCs, which can hold multiple electrons in their heme structures, form complex networks capable of electron transfer from the cytoplasmic membrane to the cell exterior for the reduction of extracellular electron acceptors in proximity of the cell[20, 21]. To better understand syntrophic metabolism under conductive conditions—particularly in low-temperature (20 °C) digesters where metabolic limitations are severe—it is critical to identify active taxa and their functional responses. Gene-centric metagenomic and metatranscriptomic analyses offer powerful means to identify gene expression involved in substrate oxidation and electron transfer[22, 23]. Moreover, the effects of conductive materials and non-conductive particles, such as ZVI versus silicon-coated ZVI particles (hereafter ZVI@SiO_2_), on microbial composition, electron transfer pathways, and gene regulation remain poorly understood. Addressing these gaps is essential for optimizing anaerobic digestion performance under energy-limited conditions.

In this study, we investigate how ZVI and ZVI@SiO_2_ particles modulate microbial syntrophic metabolism, community assembly, and electron transfer mechanisms in anaerobic digestion systems receiving ozone treated waste activated sludge from a full-scale wastewater facility and operated at 20 °C and 20-day SRT. By integrating metagenomic and metatranscriptomic analyses, we characterize the functional potential and expression profiles associated with SCFA oxidation and methanogenesis, evaluate the biogenesis and activity of MHCs, and assess the contribution of DIET to electron flow within ZVI-associated communities. This work provides new insights into how conductive materials shape syntrophic partnerships and energy conservation in engineered anaerobic environments.

## 2 Materials and methods

### 2.1 Sample preparation from ZVI enhanced anaerobic digestor of waste activated sludge

Semi-batch anaerobic reactors (400 mL working volume) were operated over 144 days at 20 °C to steady-state with ozonated waste activated sludge (10 g-Total solide/L) under three conditions: control, 5 g/L ZVI (conductive), and 5 g/L ZVI@SiO_2_ (non-conductive). Each reactor was maintained at an SRT of 20 days, and magnetic separation was used to recover both ZVI and ZVI@SiO_2_ particles. Reactor performance and replication details are provided in Supplementary Table S1.

### 2.2 Metagenomic Sequencing and MAG Reconstruction

DNA was extracted from 10 bulk sludge samples and 8 particle biofilm samples. Equal mass from each sample were pooled for Nanopore sequencing using the Ligation Sequencing Kit V14 (SQK-LSK114, Oxford Nanopore Technologies) on a PromethION R10.4.1 chemistry flow cells (FLO-PRO114M, Oxford Nanopore Technologies). Base calling was performed using Dorado v0.7.3 using the sup@v5.0.0 model, yielding 197.42 Gbp of passed reads, and long reads were assembled de novo with Flye v2.9[24]. Binning was conducted with GraphMB v0.1.2[25], and MAG quality was assessed using CheckM2 v1.1.0[26]. A total of 447 MAGs with ≥70% completeness and ≤10% contamination were retained. Functional annotation was carried out with Prokka v1.14.5[27], and taxonomy was assigned using GTDB-Tk v2.4.0 (GTDB release R220)[28]. The construction and curation of a phylogenetic tree of the MAGs, along with detailed metagenomic sequencing method, are described in the Supplementary Methods 3.2.

### 2.3 Metatranscriptomic sequencing and analyses

Total RNA was extracted from the same samples used for DNA extraction, followed by DNase treatment and rRNA depletion using the NEBNext® Bacteria rRNA Depletion Kit (NEB #E7850), respectively. Libraries were prepared using the NEBNext Ultra II Directional RNA Library Prep Kit for Illumina (NEB #E7760, NEB #E7765) and sequenced on an Illumina NovaSeq6000 platform (2 × 150 bp) at McGill Genome Center. Ribosomal RNA was removed using SortMeRNA v4.3.7[29]. Processed mRNA reads were aligned to the 447 MAGs reference database constructed from metagenomic sequencing using STAR[30] and quantified using SALMON[31] and featureCounts[32]. Processing was managed using nf-core/rnaseq v3.18.0[33]. Details of the metatranscriptomic sequencing method and pipeline configuration are provided in Supplementary Methods 3.3.

### 2.4 Taxonomic and functional profiling

Taxonomic classification of metatranscriptomic reads mapped to the metagenomic assembly was conducted using Kraken2 v2.1.5[34] with the BLAST nucleotide (nt) database, and relative abundance was estimated using Bracken v2.9[35] with a 150 bp read length. Microbial diversity analysis was analysed using the “vegan” package in R[36]. Genes involved in syntrophic acetate oxidation via the reversed Wood–Ljungdahl pathway, propionate oxidation via the methylmalonyl-CoA pathway, butyrate oxidation via the β-oxidation pathway, and methanogenesis were selected for differential expression analysis using DESeq2[37]. KEGG Orthologs (KOs) were annotated using eggNOG-mapper v2[38] to enable pathway-level metabolic prediction. Pathway enrichment analysis was performed using gene set enrichment analysis (GSEA) to identify overrepresented KEGG metabolic functions. Electroactive type IV pili (e-pili) were identified by inspecting pilA subunits based on aromatic amino acid density (Supplementary Methods 3.4.1). Multiheme c-type cytochromes (MHCs) were detected based on conserved amino acid motifs characteristic of known MHC proteins (Supplementary Methods 3.4.2).

## 3 Results and discussion

### 3.1 Enrichment and functional roles of taxa on conductive particles

Metagenomic binning and assembly of long-read from Nanopore sequencing yielded a total of 447 metagenome-assembled genomes (MAGs) from the combined DNA samples of the experimental anaerobic digesters, each meeting quality thresholds of ≥70% completeness and ≤10% contamination (Figure 1a, Table S2). These MAGs encompassed 437 bacterial and 10 archaeal genomes, spanning 44 bacterial and 4 archaeal phyla, thereby representing a broad cross-section of the microbial community. Functional potential was assessed by the presence of key KEGG Orthologs (KOs) corresponding to core metabolic steps within each pathway. Among the bacterial MAGs, 116 showed at least 60% pathway completeness for syntrophic acetate oxidation via the reversed Wood–Ljungdahl pathway, while 46 exhibited comparable KO coverage for syntrophic butyrate oxidation via the β-oxidation pathway, and 145 for propionate oxidation via methylmalonyl-CoA pathways.

**Figure 1.**
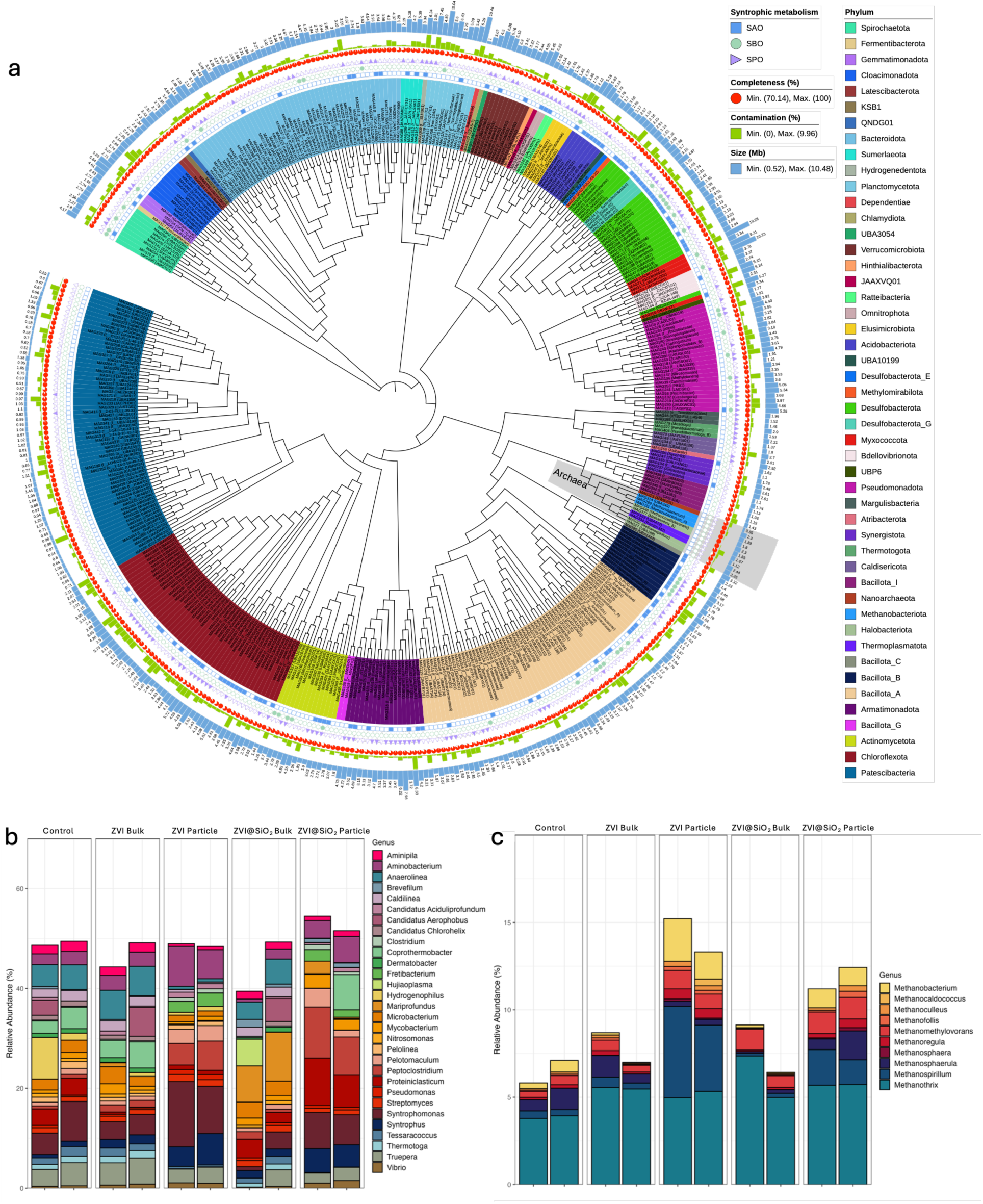
Phylogenetic relationship among MAGs pooled from all reactor conditions (a) and transcriptional activity for the top 30 bacterial genera (b) and the top 10 methanogenic archaeal genera (c) per reactor condition. a) From inner to outer colored rings: (1) phylum-level taxonomy; metabolic functions present: (2) syntrophic acetate oxidation (SAO, solid blue squares), (3) syntrophic butyrate oxidation (SBO, solid green circles), (4) syntrophic propionate oxidation (SPO, solid purple triangles), (5) genome completeness (assessed by CheckM2); (6) genome contamination (CheckM2); and (7) MAG size.

ZVI particle-associated biofilm communities exhibited the highest second-order Gini-Simpson index among all conditions based on species-level relative transcript abundance (Figure S1a), indicating greater species diversity—consistent with findings previously reported[9]. Beta diversity was visualized using a principal coordinate analysis (PCoA) plot based on Bray-Curtis distances (Figure S1b). PCoA axis 1 explained 63.9% of the total variation in community composition, primarily reflecting differences in location (bulk vs. particle), consistent with the clustering patterns observed in previous work at the same temperature[9].

Genus-level differences of bacterial and archaeal relative transcript abundances across reactor conditions were estimated using k-mer based taxonomic classification (Figure 1b and c). Among bacteria, the syntrophic genera *Syntrophomonas* and *Syntrophus* were consistently enriched on the surface of both ZVI and ZVI@SiO_2_ particles compared to their respective bulk biomass, along with the Stickland amino acid bacteria *Aminobacterium*. These taxa exhibited their highest relative abundance on the surface of ZVI particles. Functional annotation (Figure 1a) suggested that MAG275 (order *Syntrophomonadales*) potentially supports syntrophic acetate oxidation (SAO), syntrophic butyrate oxidation (SBO), and syntrophic propionate oxidation (SPO) pathways (≥60% completeness), while one MAG (MAG430, genus *Syntrophus*) showed similar potential; the MAG104 (family *Aminobacteriaceae*) lacked these functions. *Peptoclostridium* was also enriched on both particle types, but its transcriptional activity was observed on the ZVI@SiO_2_ surface. In contrast, *Anaerolinea* was predominantly enriched in the bulk sludge across all conditions.

Among archaea, *Methanothrix* was the most transcriptionally active genus across all conditions, accounting for 3.78–7.36 % of total transcripts. On average, it represented 69.62% of methanogen transcripts in bulk sludge, compared to only 42.37% on particle surfaces. Overall, the ZVI particle condition exhibited the highest transcriptional activity of methanogens, reaching up to 15.21%. This enrichment was primarily driven by *Methanobacterium* and *Methanospirillum*.

Conductive materials shaped the functional roles of enriched syntrophic bacteria and their methanogenic partners. *Syntrophomonas*, a key butyrate-oxidating syntroph, was previously shown to engage in direct interspecies electron transfer (DIET) with methanogens in the presence of hydrochar[39]. Electrons released through the β-oxidation pathway were transferred via reverse electron transport involving the *fix* complex, which mediates electron flow from electron transfer flavoprotein (ETF) to the membrane-bound menaquinone (MK) pool, and ultimately to external acceptors via c-type cytochromes or e-pili[40–42]. Under granular activated carbon (GAC) supplementation, *Syntrophus* participated in SAO with hydrogenotrophic methanogens such as *Methanobacterium*, through DIET enabled by GAC conductivity[43]. *Aminobacterium*, known to degrade amino acids, showed enhanced expression of DIET-related pathway under hydrochar addition[39, 44]. In this study, results showed that ZVI enriched the transcriptional activity of these syntrophic taxa and may have also stimulated gene expression across diverse metabolic pathways. *Peptoclostridium*, an amino acid degrader, was putatively involved in SAO in cooperation with methanogens[45, 46]. Its versatility in mediating either indirect electron transfer or DIET through magnetite likely contributed to its enrichment on both ZVI@SiO_2_ and ZVI surface[47].

*Anaerolinea*, a carbohydrate degrader, was enriched in the bulk sludge, potentially supplying key intermediates (e.g., acetate, lactate, hydrogen, and formate) to support syntrophic metabolism and methanogenesis across both sludge and particle communities[48]. Its consistent enrichment in control reactors (vs. biochar or GAC-amended systems) further underscores its metabolic role[49].

Among archaea, *Methanothrix* thrived particularly under mesophilic and low-temperature conditions, accounting for a dominant share of acetoclastic methanogenesis in the bulk sludge at 20 °C[50]. Meanwhile, *Methanospirillum* and *Methanobacterium*, both hydrogenotrophic methanogens, were enriched under ZVI addition, consistent with enhanced electron availability [51].

### 3.2 Gene-centric and metabolic pathway comparison of different conditions

Pairwise comparisons of differentially expressed genes (DEGs) revealed that bacterial communities associated with ZVI particle biofilms exhibited more transcripts in ZVI biofilm than in the associated bulks, suggesting elevated metabolic activity under conductive conditions (Figure S1). Furthermore, particle-associated communities demonstrated consistently high levels of transcriptional differences (up- and downregulated genes proportions), with over 25% of genes significantly differentially expressed in both bacteria and archaea domains. KEGG pathway enrichment analysis showed enrichment in amino acid and carbohydrate metabolism, nucleotide metabolism, translation, and energy-related processes in ZVI particle-associated communities (Figure S2). Notably, methane metabolism was consistently enriched in ZVI-associated conditions, indicating enhanced methanogenic capacity with supplementation of conductive material. These results collectively suggest that conductive ZVI particles enhanced the activity of microbial biomass, especially within biofilm-associated niches.

### 3.3 Methanogenesis pathways activity and gene expression across conditions and MAGs

For hydrogenotrophic methanogenesis utilizing CO_2_ as an electron acceptor, ZVI particle surfaces showed similar gene expression patterns to ZVI@SiO_2_ particle surfaces, with both differing from their respective bulk sludge and the control (Figure 2). The genes *fwdC* and *mer* were significantly upregulated at the ZVI particle surface compared to bulk sludge and control, respectively. In ZVI@SiO_2_ particles, *mer* and *mtd* were upregulated relative to their own bulk sludge and the control, with additional upregulation of *fwdC* and *mch* compared to their bulk. In the acetoclastic methanogenesis pathway, *cdhABC* was significantly upregulated in ZVI particles compared to ZVI@SiO_2_ particles, mainly due to greater downregulation in the ZVI@SiO_2_ particles then the downregulation in the ZVI comparing to control and their own bulk sludge. *cdhD* was upregulated in all comparisons, with significant differences in ZVI particle vs. control and ZVI@SiO_2_ particle vs. its own bulk sludge. Both particle surfaces showed upregulation of *ack*, *acs*, and *pta* genes compared to the control, and upregulation of *ack* and *pta* compared to their own bulks, but no difference between ZVI and ZVI@SiO_2_ particles. For methanol-based methanogenesis, *mtaBC* exhibited transcriptional upregulation on both particle surfaces compared to the control and their respective bulk sludge. *mcrABCDG*, encoding the methyl-coenzyme M reductase complex, showed the highest relative abundance at ZVI particle surfaces, and both ZVI and ZVI@SiO_2_ particles showed significant upregulation compared to control and their own bulks.

**Figure 2.**
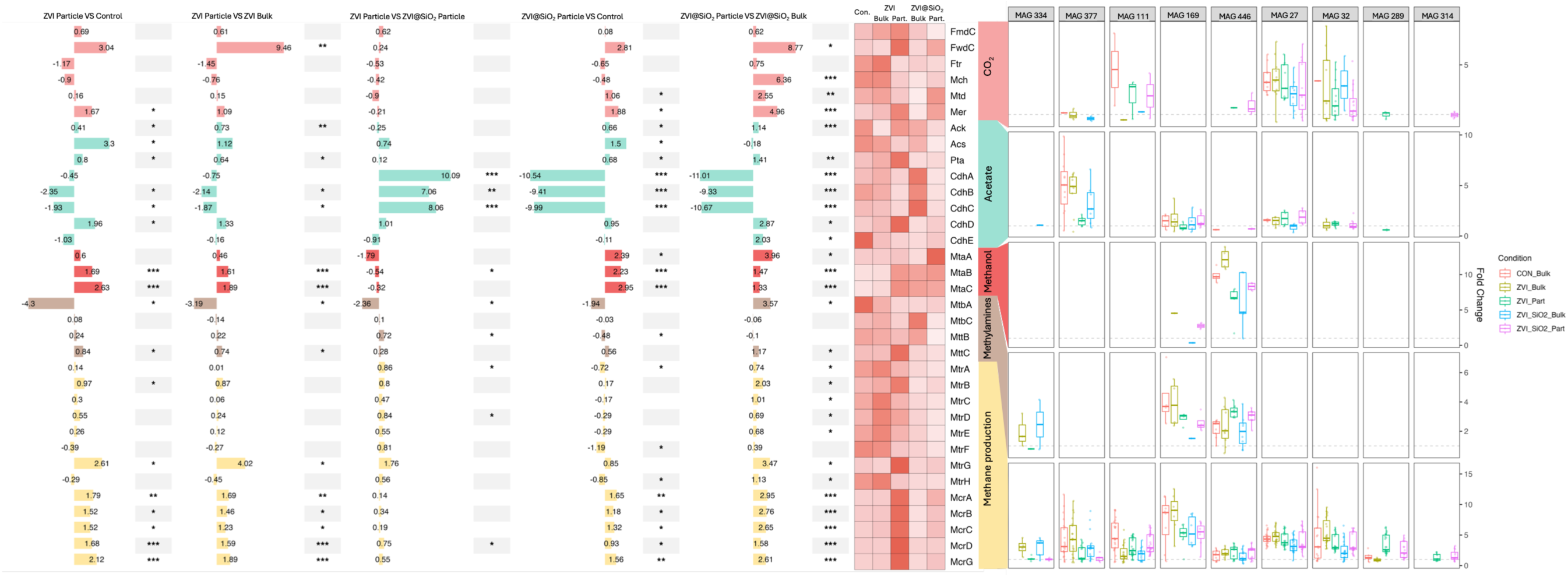
Key enzymes involved in methanogenesis from different electron donner: carbon dioxide, acetate, methanol, methylamines, and overall shared enzymes for methane production with their relative encoded transcript abundance, differential expression profiles, and fold change of PFRK of different methanogenesis pathways from each MAGs. Hydrogenotrophic methanogenesis enzymes: Fmd formylmethanofuran dehydrogenase, Ftr formyltransferase, Fwd formylmethanofuran dehydrogenase, Mch methenyl-H4MPT cyclohydrolase, Mer methylene-H4MPT reductase, Mtd F420-dependent methylene-H4MPT dehydrogenase; Acetoclastic methanogenesis enzymes: Ack acetate kinase, Pta phosphotransacetylase, Acs acetyl-CoA synthase, Cdh carbon monoxide dehydrogenase/acetyl-CoA synthase complex; Methanol-based methanogenesis enzymes: Mta methanol methyltransferase; Methylamine-based methanogenesis: Mtb methylamine methyltransferase, Mtt trimethylamine methyltransferase; shared methane production enzymes: Mcr methyl-coenzyme M reductase, Mtr tetrahydromethanopterin S-methyltransferase. Values represent duplicates. Asterisks indicate statistical significance: p ≤ 0.05 (*), p ≤ 0.01 (**), p ≤ 0.001 (***).

The nine MAGs identified as methanogens demonstrated distinct methanogenesis strategies and transcriptional responses across experimental conditions. MAG 334 exhibited methylamine-dependent methanogenesis with upregulated gene expression in both ZVI and ZVI@SiO_2_ bulk sludge. MAG 337 primarily expressed acetoclastic methanogenesis genes, showing upregulation in all conditions except the ZVI@ SiO_2_ particle surface, with stronger expression observed in bulk sludge relative to particle surfaces for both acetate-conversion and methane-production genes. MAG 111 was classified as a hydrogenotrophic methanogen and showed elevated expression at particle surfaces and in the control condition. MAG 169 encoded both acetoclastic and methylamine-based methanogenesis pathways, but the transcriptional profile indicated a stronger bias toward methylamine utilization across conditions. MAG 446 also exhibited combined methanol- and methylamine-driven methanogenesis, with consistent expression across treatments. MAGs 27 and 32 harbored genes for both hydrogenotrophic and acetoclastic pathways; however, only hydrogenotrophic methanogenesis showed increased expression. Lastly, MAGs 289 and 314 displayed upregulation of hydrogenotrophic methanogenesis genes exclusively at the particle surfaces, suggesting niche-specific activity.

The enriched expression of methanogenesis-related genes on particle surfaces, especially in ZVI-associated communities, highlights the role of conductive materials in fostering archaeal metabolic activity. The co-activation of upstream genes such as *mer* and *mtd*, which mediate early steps in hydrogenotrophic CO_2_ reduction, points to enhanced energy conservation via F_420_-dependent electron flow[52]. The upregulation of *frhABG* (F_420_-reducing hydrogenase) in the particles surface (Figure S3) further supported the activation of these steps, as it would provide sufficient electrons for the redox reactions. The consistent upregulation of the genes for the *frhABG* complex, which regenerates reduced coenzyme F_420_ necessary for CO_2_ reduction, suggests an elevated hydrogenotrophic methanogenic potential on ZVI particles[53]. Incubated with ZVI, *fwdC* and *mer* exhibited high abundance in the co-culture of *Geobacter* and *Methanothrix*[54].

Expression patterns of acetoclastic methanogenesis genes showed that for both particles they have upregulated trends to oxidize acetate to acetyl-CoA either through *ack* and *pta* genes or with additional *acs* step[55]. However, this upregulation may not necessarily indicate active acetoclastic methanogenesis, as acetyl-CoA serves as a central metabolite not only for methane production but also for anabolic processes, including biomass synthesis[56]. The *cdhABC* gene cluster, encoding the oxidoreductase complex responsible for converting acetyl-CoA to CO_2_ while transferring the methyl group to CH3-CoFeSP, was consistently downregulated across all conditions compared to the control[57]. The downregulation was more pronounced in ZVI@SiO_2_ particles, but even ZVI particles showed lower *cdhABC* expression relative to control and bulk sludge. This suggests a functional bottleneck in the oxidative cleavage of acetyl-CoA under particle-associated conditions. This partial decoupling between acetyl-CoA production and complete oxidation to CO_2_ implied that acetate assimilation might preferentially support biosynthetic pathways rather than energy generation through acetoclastic methanogenesis. Thus, despite the increased capacity to convert acetate to acetyl-CoA, the suppressed *cdhABC* expression suggested a diminished flux towards methane via acetoclastic methaogenesis, with a potential shift towards alternative syntrophic acetate oxidation pathway.

Methanol and methylamine utilization pathways were transcriptionally active, with evidence of distinct MAG-level specialization.

### 3.4 Differential enrichment and expression of SCFA oxidation pathways

The downregulation of key transcripts involved in the acetoclastic methanogenesis pathway suggested a metabolic constraint —namely, limited capacity to oxidize acetate via the acetoclastic methanogenesis. This raised the question of whether acetate oxidation is increasingly routed via syntrophic partnerships, particularly through SAO pathways, whereby syntrophic bacteria oxidize acetate to CO_2_, hydrogen, formate, or potential electron. To explore the functional landscape of short-chain fatty acid (SCFA) oxidation and its potential linkage to enhanced methanogenesis under ZVI treatment, the transcript abundance profiles of key enzymes involved in syntrophic acetate oxidation (SAO), syntrophic propionate oxidation (SPO), and syntrophic butyrate oxidation (SBO) (Figure 3) were investigated. These metabolisms were respectively represented by the reversed Wood–Ljungdahl, the methylmalonyl-CoA, and the β-oxidation pathways.

**Figure 3.**
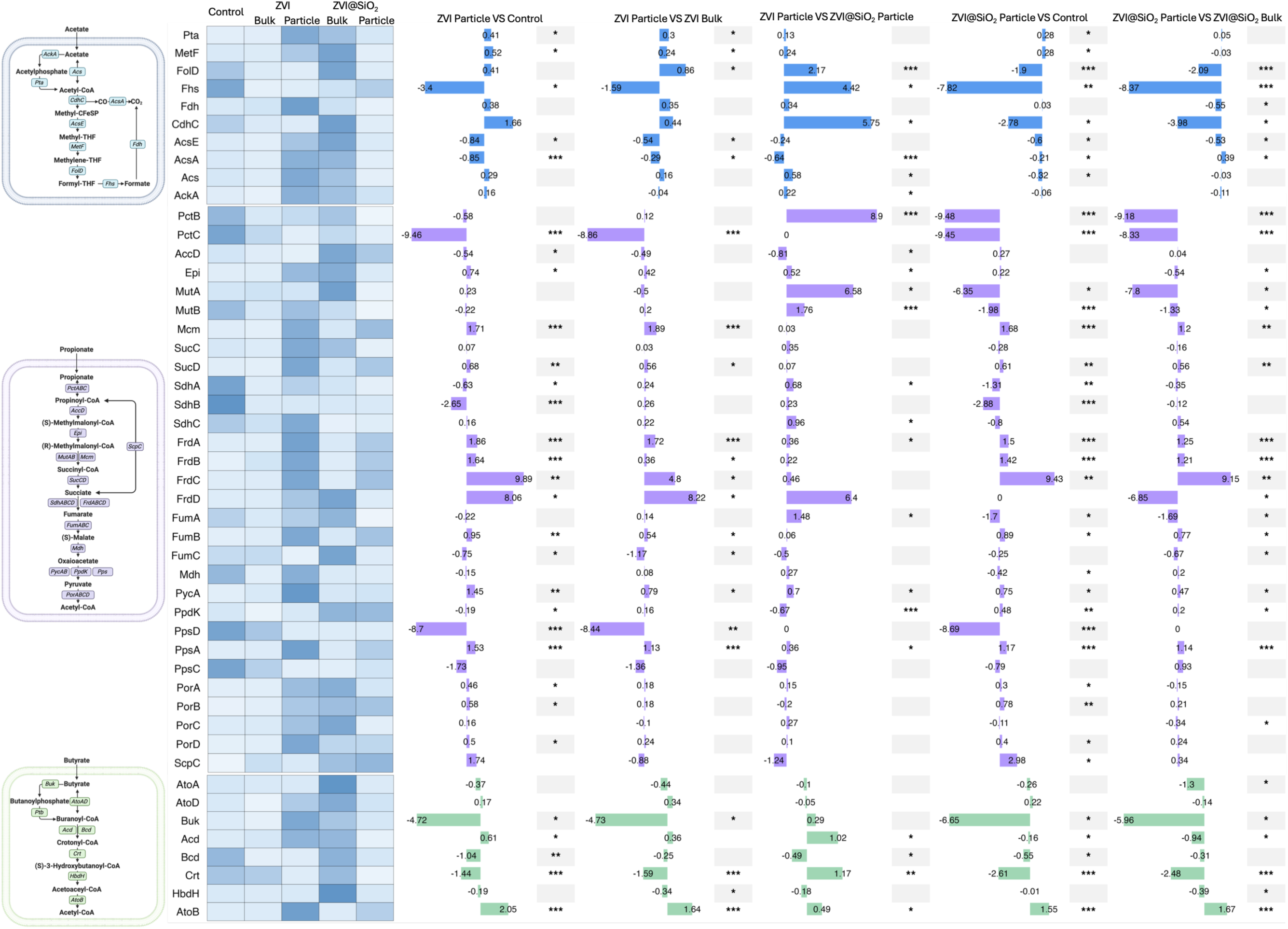
Key metabolic pathways and enzymes involved in syntrophic acetate oxidation (SAO), syntrophic propionate oxidation (SPO), and syntrophic butyrate oxidation (SBO), along with their relative encoded transcript abundance and differential expression profiles. SAO enzymes: Ack acetate kinase, Acs acetyl-CoA synthase, Cdh carbon monoxide dehydrogenase/acetyl-CoA synthase complex, Fdh formate dehydrogenase, Fhs formate–THF ligase, Fol methenyl–THF cyclohydrolase, MetF methylene–THF reductase, Pta phosphotransacetylase. SPO enzymes: Acc acetyl-CoA carboxylase, Epi methylmalonyl-CoA epimerase, Frd fumarate reductase, Fum fumarate hydratase, Mcm/Mut methylmalonyl-CoA mutase, Mdh malate dehydrogenase, Por pyruvate:ferredoxin oxidoreductase, Pps phosphoenolpyruvate synthase, Pct propionate-CoA transferase, Pyc pyruvate carboxylase, Scp succinyl-CoA:propionate CoA-transferase, Sdh succinate dehydrogenase, Suc succinyl-CoA synthetase. SBO enzymes: Acd acyl-CoA dehydrogenase, Ato acetoacetyl-CoA transferase, Bcd butyryl-CoA dehydrogenase, Buk butyrate kinase, Crt enoyl-CoA hydratase, Hbd 3-hydroxybutyryl-CoA dehydrogenase. Values represent duplicates. Asterisks indicate statistical significance: p ≤ 0.05 (*), p ≤ 0.01 (**), p ≤ 0.001 (***).

For SAO, transcript relative abundances were highest in the ZVI particle biofilm and ZVI@SiO_2_ bulk sludge samples, ranking first and second among all conditions. Although transcripts encoding enzymes catalyzing downstream reactions—such as *cdhC* (acetyl-CoA to methyl-THF), *folD* (methyl-THF to formyl-THF), and *fhs* (formyl-THF to formate)—were relatively low in abundance overall, the majority of other core SAO genes were enriched in the ZVI particle biofilm. DESeq2 analysis revealed significant upregulation of *folD*, *fhs*, and *cdhC* in ZVI particle biofilms relative to ZVI@SiO_2_ particle biofilms. Notably, *folD* and *cdhC* were also significantly upregulated compared to both the control and ZVI bulk sludge, suggesting a key role in driving acetate oxidation. While *fhs* expression was lower relative to control and ZVI bulk, its expression in ZVI particle biofilms remained elevated when compared to ZVI@SiO_2_ biofilms, reflecting a context-dependent shift. However, the *acsA* showed significant downregulation when ZVI particle biofilm was compared to control reactor biomass, its own bulk sludge, and ZVI@SiO_2_ particle biofilm.

For SPO, 20 of 30 core pathway genes—including *epi*, *mutB*, *mcm*, *sucCD*, *sdhAC*, *frdABCD*, *fumAB*, *ppsA*, and *porABCD*—exhibited the highest or second-highest transcriptional activity in the ZVI particle biofilm, reflecting a strong enrichment (67%) of pathway capacity under this condition. Metatranscriptomic analysis confirmed that genes encoding *pctB* (propionate to propionyl-CoA) and *mutAB* (methylmalonyl-CoA to succinyl-CoA) were significantly upregulated in ZVI particle biofilms compared to ZVI@SiO_2_. More broadly, comparisons between particle-associated and bulk-associated communities (including control sludge) revealed a conserved pattern of upregulation (e.g., *mcm*, *frdABCD*, *ppsA*) and downregulation (e.g., *pctC*, *ppsD*) in the ZVI particle treatment. These transcriptional shifts were consistent with enhanced SPO activity, as the upregulated transcripts are involved in the methylmalonyl-CoA pathway—a key route for syntrophic propionate oxidation.

For SBO, unlike SAO and SPO, the ZVI@SiO_2_ bulk sludge displayed the highest number of transcripts in terms of relative abundance. In the ZVI particle treatment, however, transcripts such as *atoD*, *buk*, *acd*, and *atoB* ranked among the most abundant or second-most abundant. Transcriptionally, *acd* and *crt* were significantly upregulated in ZVI particle biofilms versus ZVI@SiO_2_ particles, indicating stimulation of key steps in the butyrate oxidation pathway. Further comparisons between particles and their respective bulk counterparts showed consistent upregulation of *atoB* and downregulation of *buk*, *bcd*, and *crt*, suggesting divergent metabolic modulation between surface-attached and planktonic microbial communities. The overall enriched encoded transcriptional activity and upregulated differential expression among three syntrophic oxidation pathways suggested that on the surface of ZVI, the SAO and SPO had been promoted relative to ZVI@SiO_2_ surface. Within SAO, the upregulated and downregulated genes suggested that methyl branch was mainly the contributor to oxidize acetate to CO_2_ on ZVI particle surface while ZVI@SiO_2_ surface used carbonyl branch to produce CO_2_. In addition, the upregulation expression of the formate-THF ligase encoded gene (*fhs*), which served as a biomarker for SAO activity determination, also indicated the activity of SAO on ZVI particle surface[58].

For SPO, metatranscriptomic profiles revealed contrasting patterns in propionate activation between treatments. Genes for both *pctB* and *pctC*—subunits of propionate-CoA transferase (*pct*)—were downregulated in ZVI@SiO_2_ particle biofilms compared to the control and ZVI@SiO_2_ bulk sludge, suggesting impaired propionate activation under non-conductive conditions. In contrast, *pctB* was significantly upregulated in ZVI particle biofilms relative to ZVI@SiO_2_, while *pctC* exhibited no differential expression. Interestingly, although *pctB* showed no significant change compared to the control, *pctC* was downregulated in the ZVI particle biofilm, implying that *pctB* may be the dominant subunit driving propionate activation in conductive environments. Given that this activation step is energetically unfavorable, it is typically coupled with downstream exergonic acetyl-CoA deactivation[59], indicating a potential syntrophic adaptation to support energy conservation in ZVI-treated systems. *mutAB*, a hallmark of the methylmalonyl-CoA pathway, did not show significant enrichment in the ZVI particle biofilm relative to control or ZVI bulk sludge. However, its consistent depletion in ZVI@SiO_2_ samples suggests a suppression of SPO metabolism in non-conductive conditions. Additionally, genes encoding fumarate reductase (*frd*), which catalyzes the energetically unfavorable oxidation of succinate to fumarate using methylmenaquinol as an electron donor, were significantly upregulated in the ZVI particle biofilm compared to both control and bulk sludge[60], further supporting enhanced SPO activity at the particle surface under conductive conditions.

### 3.5 Extracellular electron transfer mechanisms: electroactive pili and multiheme c-type cytochrome

#### 3.5.1 Electroactive type IV pili and pili expression and distribution

To further investigate the mechanisms underlying electron transfer in these syntrophic bacteria, we examined extracellular electron transfer structures. Electroactive type IV pili (e-pili) were identified based on aromatic amino acid density thresholds rather than on *pilA* annotations from Prokka (as in MAG 126), due to the high phylogenetic and structural diversity of e-pili, which limits the reliability of annotation-based identification[61]. Seven MAGs met the e-pilin criteria (Figure 4a), exhibiting mature lengths of 96–150 amino acids, aromatic density between 9.3% and 12.2%, and maximum aromatic-free gaps of 22 amino acids. These MAGs were primarily affiliated with *Desulfobacterota* and *Cloacimonadota*, except MAG 351, which belonged to *Bdellovibrionota*.

**Figure 4.**
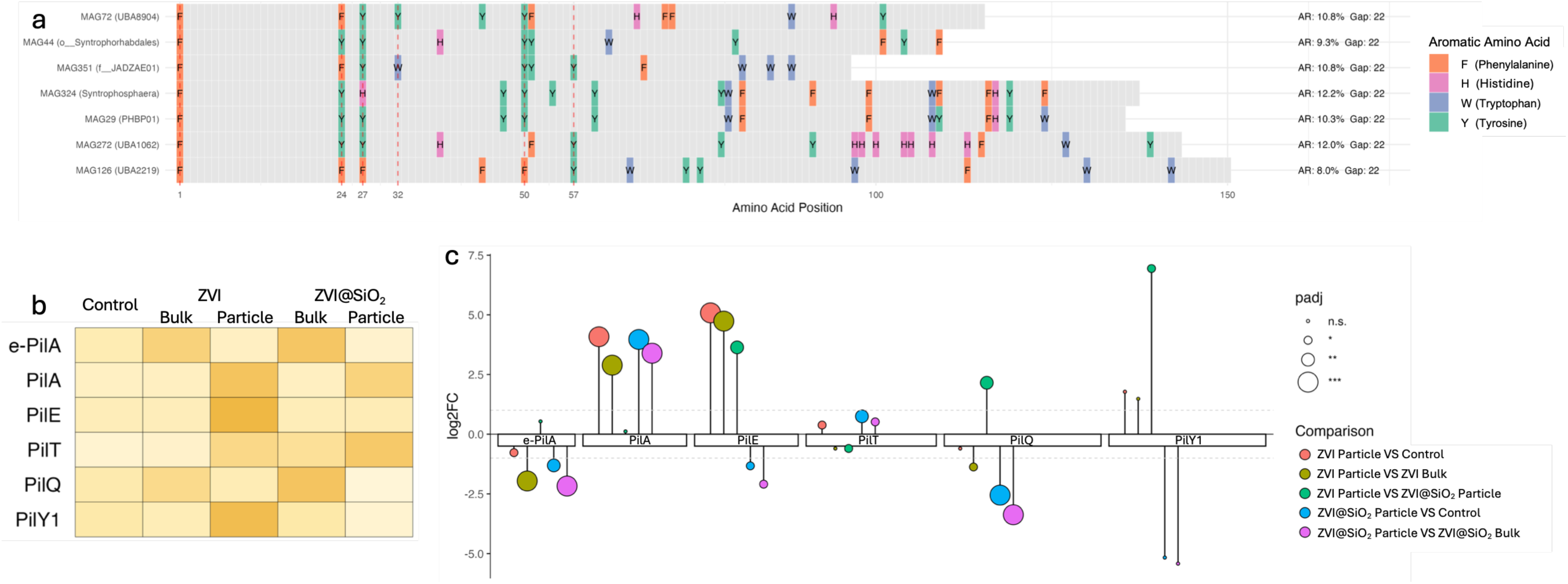
Profiles of e-pilins and pili genes. a) Predicted amino acid characteristics of pilin proteins from MAGs with putative e-pilins. b) pili protein encoded transcript relative abundance among samples. c) Differential expression of pili protein-encoding genes from pairwise comparisons. Note: a) MAG126 is shown as a non-conductive pilin reference. Red vertical dashed lines indicate conserved aromatic residues of e-pilins. The grey box is non-aromatic residues. AR represents the aromatic amino acid density (% of sequence length), and Gap indicates the longest stretch without aromatic residues. c) Circle size reflects statistical significance based on adjusted p-values (padj): n.s. (not significant, padj > 0.05), * (padj ≤ 0.05), ** (padj ≤ 0.01), *** (padj ≤ 0.001). Grey dash lines are where log2 fold change is 1 or −1.

In terms of relative transcript abundance, e-*pilA* genes were most enriched in ZVI@SiO_2_ bulk sludge, followed by ZVI bulk sludge, while *pilA*, *pilE*, and *pilY1* showed highest transcriptional activity at the ZVI particle surface (Figure 4b). Differential gene expression analysis revealed that e-*pilA* genes were generally downregulated on particle surfaces compared to control and their respective bulk sludge, with no significant differences between ZVI and ZVI@SiO_2_ particle surfaces (Figure 4c). In contrast, the non-conductive *pilA* gene displayed upregulation on particle surfaces relative to control and bulk conditions. *pilE* and *pilY1* were significantly upregulated in ZVI particle surfaces compared to control, its own bulk, and ZVI@SiO_2_ particles.

Although most of the MAGs that containing e-pili were syntrophic bacteria, they are not enriched on the surface of ZVI to perform the DIET. Instead, e-pili are more abundant in the bulk sludge samples. This could explain that, if DIET happened via the ZVI, electroconductive bacteria tend to preserve the energy in pili synthesis while using conductive material directly to deliver the electron to methanogens[11]. The enrichment of non-conductive *pilA* on the surface of both particles could serve other function of pili to provide attachment function for bacteria on the surface[62]. In addition, the *pilE* and *pilY1* enrichment and upregulation on the surface of ZVI could executive the adhesive function of these two encoding genes[63].

#### 3.5.2 Cytochrome biogenesis and multiheme c-type cytochrome expression

Within the System I c-type cytochrome biogenesis pathway (*ccmABCDEFGH*), only three subunits—*ccmC*, *ccmE*, and *ccmF*—were detected, each showing the highest relative abundance in different sample types (ZVI particle, ZVI@SiO_2_ bulk, and control, respectively). Notably, *ccmF* was significantly downregulated in the ZVI particle surface compared to the control, its own bulk sludge, and ZVI@SiO_2_ particle surface. In contrast, the System II biogenesis genes (*ccsA* and *ccsB*) were significantly upregulated on the ZVI particle surface compared to the ZVI@SiO_2_ particle surface.

For multiheme cytochromes, the ZVI particle surface exhibited approximately twice as many upregulated genes as the ZVI@SiO_2_ particle surface (Figure 5b). Bubble plots of individual MHC protein-encoding genes revealed stronger expression in the ZVI particle surface across most genes, particularly *hao1*, *imcH*, *nrfA*, *nrfH*, *omcB*, *pcrC*, and *petJ* (Figure 5c). The ZVI@SiO_2_ particle surface exhibited the lowest diversity of expressed MHC types, while bulk sludges—including the control bulk—showed the broadest coverage of MHC-encoding genes.

**Figure 5.**
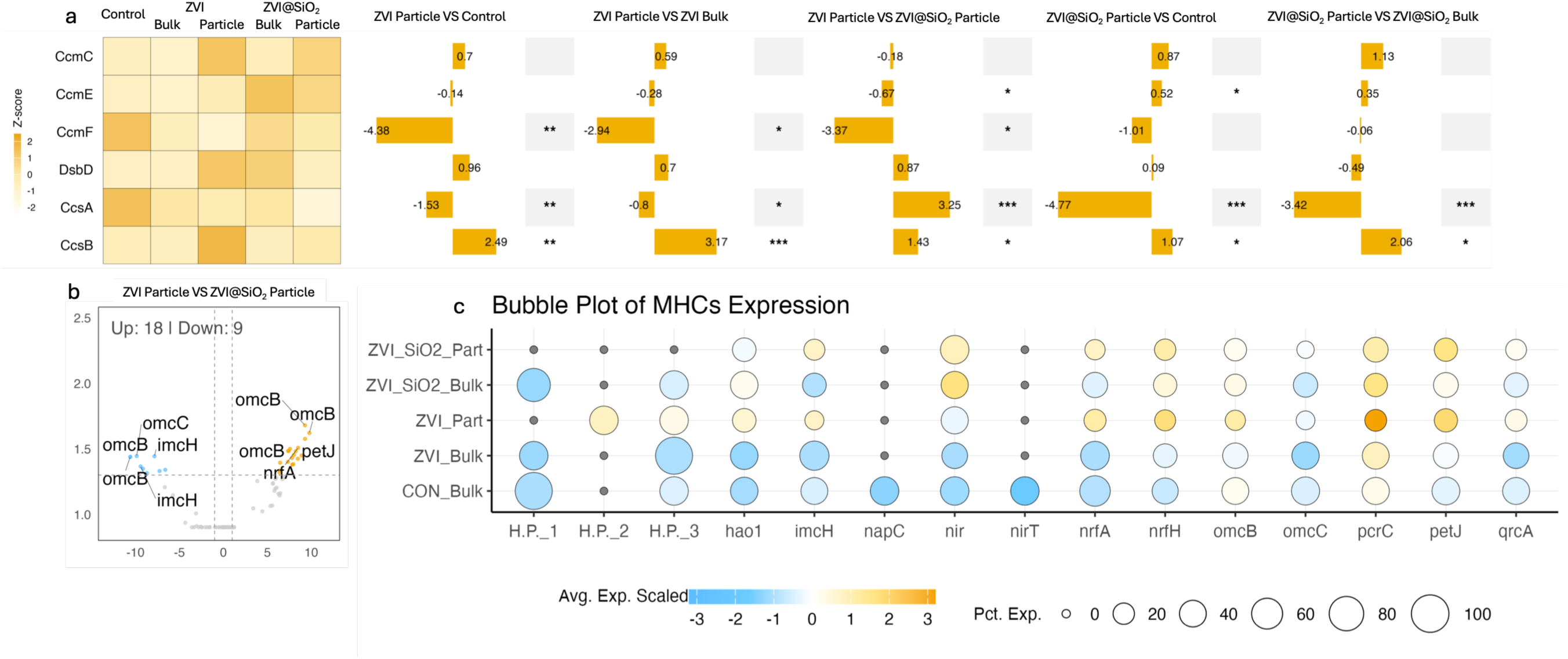
Profiles of c-type cytochrome biogenesis genes and multiheme cytochromes (MHCs) expression. a) c-type cytochrome biogenesis encoded transcript relative abundance and differential expression. b) Volcano plots of differentially expressed genes (DEGs) of multiheme cytochromes encoding from DESeq2 analysis between ZVI particle biofilm vs. ZVI@SiO2 particle biofilm. c) Bubble plot of annotated multiheme cytochromes protein encoding gene expression. System I: Ccm cytochrome c maturation. System II: Ccs cytochrome c synthesis. System I and II shared: Dsb disulfide bond formation. Asterisks indicate statistical significance: p ≤ 0.05 (*), p ≤ 0.01 (**), p ≤ 0.001 (***).MHCs: Hao1 hydroxylamine oxidoreductase, Imc inner membrane cytochrome, NapC periplasmic nitrate reductase cytochrome c, Nir nitrite reductase, NirT electron transfer protein for nitrite reductase, NrfA cytochrome c nitrite reductase, NrfH membrane-bound electron donor to NrfA, Omc outer membrane cytochrome, PcrC cytochrome for perchlorate reduction, PetJ cytochrome c6, Qrc quinol:cytochrome c reductase. Dot size indicates fraction of expressing protein, colored based on normalized expression levels.

The c-type cytochromes enriched on ZVI particle surfaces originate predominantly from system II (ccs-mediated) cytochrome-c synthesis. In this pathway, *ccsA* and *ccsB* assemble into a trans-membrane heme channel that uses cellular reducing equivalents to reduce *dsbD*, which in turn donates electrons to the heme cofactor[64, 65]. Models proposed that the WWD domain of *ccsA* binds the heme—liganded by adjacent histidines—to keep the iron in its reduced state before transfer to the apocytochrome CXXCH motif presented by the periplasmic domain of *ccsB*. Relative to system I (*ccm*), system II binds heme with lower affinity, thereby requiring less energy to release the mature holocytochrome c[66]. This lower-energy mechanism, combined with the ability of c-type cytochromes to provide a durable “hard-wired” electron-transfer conduit under fluctuating environmental conditions, makes system II particularly advantageous on ZVI surfaces, where freshly exposed iron is abundant. Consequently, *ccsAB* were significantly up-expressed on the ZVI biofilm, whereas no clear preference for system I genes was observed. The upregulation of cytochrome-c synthesis on ZVI was paralleled by a marked increase in multiheme cytochromes (MHCs). Among these, the *nrfA*/*nrfH* complex—widespread in δ- and ε-Proteobacteria—anchors to the membrane, where *nrfH* (a *napC*/*nirT*-family tetraheme cytochrome) donates electrons to *nrfA* for nitrite or other electron accepter[67, 68]. Similarly, *omcB*, an outer-membrane MHC of *Geobacter sulfurreducens*, functions as a trans-membrane conduit shuttling electrons from the periplasm to insoluble Fe(III) oxides during extracellular respiration[69–71]. Complementing these systems, *pcrC*—a soluble MHC involved in perchlorate respiration—accepts electrons from *napC*/*nrfH*-like donors and delivers them to the catalytic subunit *pcrA*; although important, *pcrC* can be bypassed by alternative electron routes when absent[72, 73]. Together, the preferential activation of ccs-based maturation and the concomitant enrichment of key MHCs (*nrfA/H*, *omcB*, and *pcrC*) underscore the role of ZVI surfaces in fostering efficient electron-transfer networks that are absent or attenuated on SiO_2_-coated particles and in bulk communities.

### 3.6 SAO-associated DIET mediated by multiheme cytochromes on ZVI surface

An odds ratio analysis (Figure 6a) revealed that only syntrophic acetate oxidation (SAO) showed a significant correlation with multiheme cytochromes (MHCs) when comparing ZVI to ZVI@SiO_2_ particles, suggesting that electron transfer across the outer membrane was primarily facilitated by SAO-associated MHCs on the ZVI particle surface. Apart from the identified case, no other pairwise odds ratio comparisons revealed a significant association between MHCs and any syntrophic oxidation pathway (Table S3).

**Figure 6.**
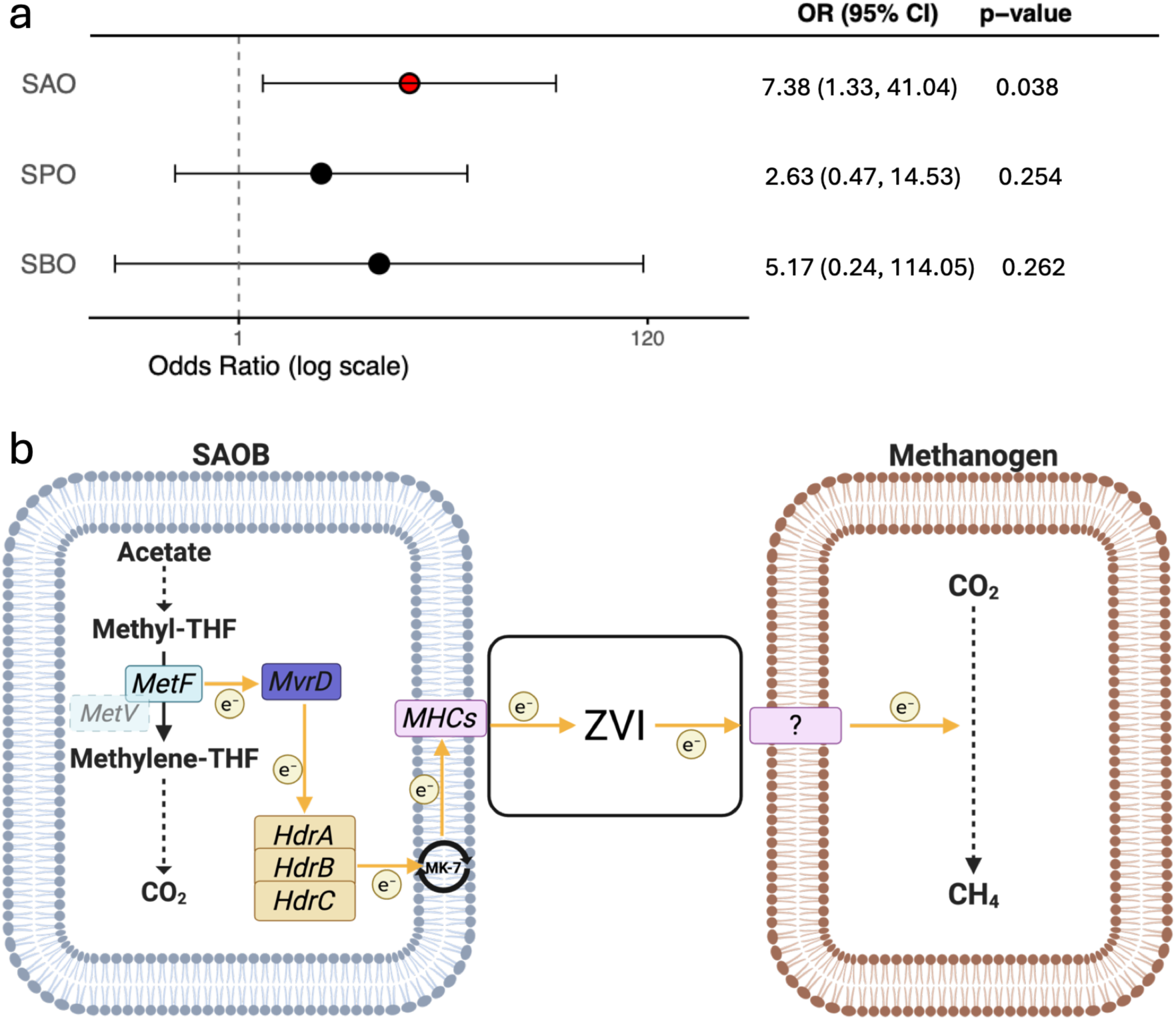
a) Odds ratio of syntrophic oxidation with multiheme cytochrome. b) Conceptual model of ZVI-promoted DIET. SAOB: syntrophic acetate-oxidizing bacteria; metF: methylenetetrahydrofolate reductase; metV: methylenetetrahydrofolate dehydrogenase/cyclohydrolase; mvrD: methyl-viologen-reducing hydrogenase; hdr: heterodisulfide reductase; MK-7: menaquinone-7; MHCs: multiheme c-type cytochromes. The dashed line indicates a simplified pathway where intermediate steps are omitted for clarity. Question mark indicates the unknown enzyme.

The results support a model (Figure 6b) in which syntrophic acetate oxidation (SAO) is facilitated through direct interspecies electron transfer (DIET) mediated by multiheme c-type cytochromes (MHCs) on the ZVI particle surface. While DIET is thermodynamically favorable under acidic conditions, conductive particles such as ZVI may overcome the thermodynamic constraints at neutral pH by supporting SAO[74, 75]. This pathway appears especially relevant in environments rich in conductive/semi-conductive materials[76, 77]. In addition, the upregulated heterodisulfide reductase (*hdrBC*) on the surface of ZVI indicated a possibility of electron transfer chain (Figure S6). Electrons generated during the oxidation of methyl-THF (tetrahydrofolate) are first accepted by a coenzyme F420-reducing hydrogenase. This enzyme passes electrons to the *hdrABC* complex (heterodisulfide reductase), which subsequently transfers them to a quinone molecule—most likely menaquinone, specifically menaquinone-7 (MK-7). Alternatively, menaquinol could also act as an electron donor to produce hydrogen gas[78]. The odds ratio analysis further strengthens this connection: only SAO showed a significant association with MHCs when comparing ZVI with ZVI@SiO_2_ particles. This implies that electrons released during acetate oxidation are likely transferred via MHCs across the outer membrane, enabling extracellular electron transfer to methanogens. Thus, ZVI particles likely serve as both an electron conduit and a niche for surface-attached SAO populations, promoting DIET.

## 4 Conclusion

In summary, ZVI particles reshaped the microbial and metabolic landscape of anaerobic digestion by enriching relative abundance and transcriptional activity of syntrophic acetate- and propionate-oxidizing bacteria alongside hydrogenotrophic methanogens. We provide evidence of preferential activation of the Wood–Ljungdahl methyl branch and the methylmalonyl-CoA pathway on the ZVI surface, supporting enhanced SCFA oxidation. ZVI also promoted the expression of hydrogenotrophic methanogenesis genes and multiheme c-type cytochromes (MHCs), particularly through upregulation of the system II cytochrome-c maturation pathway. We further report a significant correlation between syntrophic acetate oxidation and MHCs under ZVI, suggesting that DIET was facilitated by SAO via outer membrane-bound cytochromes. These results indicate that ZVI fosters a conductive surface niche for DIET-driven metabolism, with broader implications for methane production and carbon cycling in iron-rich anaerobic environments.

## Acknowledgements

We thank the McGill Genome Centre for technical support. We also gratefully acknowledge the operators and staff of the La Prairie wastewater treatment plant for granting site access and assisting with sample collection. This work was supported by a Natural Sciences and Engineering Research Council (NSERC) of Canada Collaborative Research and Development Grant (CRDPJ 500865-16) in collaboration with Air Liquide Canada.

## CRediT authorship contribution statement

**Chenxiao Liu**: Conceptualization, Methodology, Investigation, Data curation, Formal analysis, Visualization, Writing – original draft. **Patrick Lypaczewski**: Methodology, Data curation, Formal analysis, Visualization, Writing – review & editing. **Ju-Ling Liu**: Methodology, Data curation, Formal analysis, Visualization. **Jiannis Ragoussis:** Conceptualization, Resources, Supervision, Project administration. **B. Jesse Shapiro**: Conceptualization, Resources, Supervision, Project administration, Writing – review & editing. **Dominic Frigon**: Conceptualization, Funding acquisition, Resources, Supervision, Project administration, Writing – review & editing.

## Reference

1. Yadav M, Joshi C, Paritosh K et al. Organic waste conversion through anaerobic digestion: A critical insight into the metabolic pathways and microbial interactions. Metab Eng. 2022;69:323–37

2. Ge H, Jensen PD, Batstone DJ. Temperature phased anaerobic digestion increases apparent hydrolysis rate for waste activated sludge. Water Res. 2011;45:1597–606

3. Bakhshi Z, Jauffur S, Frigon D. Assessing energy benefits of operating anaerobic digesters at low temperature with solids pre-ozonation. Renew Energy. 2018;115:1303–11

4. Lin X. High-rate psychrophilic anaerobic digestion of ozone pretreated waste activated sludge: McGill University (Canada), 2019.

5. Sieber JR, McInerney MJ, Gunsalus RP. Genomic insights into syntrophy: The paradigm for anaerobic metabolic cooperation. Annu Rev Microbiol. 2012;66:429–52

6. Müller N, Worm P, Schink B et al. Syntrophic butyrate and propionate oxidation processes: From genomes to reaction mechanisms. Environ Microbiol Rep. 2010;2:489–99

7. Schink B. Energetics of syntrophic cooperation in methanogenic degradation. Microbiology and molecular biology reviews. 1997;61:262–80

8. Dev S, Saha S, Kurade MB et al. Perspective on anaerobic digestion for biomethanation in cold environments. Renew Sustain Energy Rev. 2019;103:85–95

9. Liu C, Frigon D. Boosting methane production at low temperatures: The role of zero valent iron-driven syntrophy in anaerobic digestion. bioRxiv. 2026:2026.11.24.768983 10.64898/2026.11.24.768983

10. Gahlot P, Ahmed B, Tiwari SB et al. Conductive material engineered direct interspecies electron transfer (diet) in anaerobic digestion: Mechanism and application. Environ Technol Innov. 2020;20:101056

11. Lovley DR. Happy together: Microbial communities that hook up to swap electrons. The ISME journal. 2017;11:327–36

12. Lovley DR. Syntrophy goes electric: Direct interspecies electron transfer. Annu Rev Microbiol. 2017;71:643–64

13. Almegbl AM, Rahmani AM, Kamal K et al. Retrospective of diet process for enhanced biogas production during anaerobic digestion of thermal/chemically pretreated waste activated sludge. Frontiers in Environmental Engineering. 2025;4:1597684

14. Kumar A, Hsu LH-H, Kavanagh P et al. The ins and outs of microorganism–electrode electron transfer reactions. Nature Reviews Chemistry. 2017;1:0024

15. Lovley DR, Holmes DE. Protein nanowires: The electrification of the microbial world and maybe our own. J Bacteriol. 2020;202:10.1128/jb.00331-20

16. Jin Y, Li J, Ueki T et al. Electrically conductive nanowires controlled one pivotal route in energy harvest and microbial corrosion via direct metal-microbe electron transfer. Journal of Materials Science & Technology. 2024;174:226–33

17. Vargas M, Malvankar NS, Tremblay P-L et al. Aromatic amino acids required for pili conductivity and long-range extracellular electron transport in geobacter sulfurreducens. MBio. 2013;4:10.1128/mbio.00105-13

18. Lovley DR, Malvankar NS. Seeing is believing: Novel imaging techniques help clarify microbial nanowire structure and function. Environ Microbiol. 2015;17:2209–15

19. Malvankar NS, Vargas M, Nevin KP et al. Tunable metallic-like conductivity in microbial nanowire networks. Nature nanotechnology. 2011;6:573–79

20. Edwards MJ, Richardson DJ, Paquete CM et al. Role of multiheme cytochromes involved in extracellular anaerobic respiration in bacteria. Protein Sci. 2020;29:830–42

21. Mowat CG, Chapman SK. Multi-heme cytochromes—new structures, new chemistry. Dalton Transactions. 2005:3381–89

22. Taş N, de Jong AE, Li Y et al. Metagenomic tools in microbial ecology research. Curr Opin Biotechnol. 2021;67:184–91

23. Reed DC, Algar CK, Huber JA et al. Gene-centric approach to integrating environmental genomics and biogeochemical models. Proceedings of the National Academy of Sciences. 2014;111:1879–84

24. Kolmogorov M, Bickhart DM, Behsaz B et al. Metaflye: Scalable long-read metagenome assembly using repeat graphs. Nat Methods. 2020;17:1103–10

25. Lamurias A, Sereika M, Albertsen M et al. Metagenomic binning with assembly graph embeddings. Bioinformatics. 2022;38:4481–87

26. Chklovski A, Parks DH, Woodcroft BJ et al. Checkm2: A rapid, scalable and accurate tool for assessing microbial genome quality using machine learning. Nat Methods. 2023;20:1203–12

27. Seemann T. Prokka: Rapid prokaryotic genome annotation. Bioinformatics. 2014;30:2068–69

28. Chaumeil P-A, Mussig AJ, Hugenholtz P et al. Gtdb-tk v2: Memory friendly classification with the genome taxonomy database. Bioinformatics. 2022;38:5315–16

29. Kopylova E, Noé L, Touzet H. Sortmerna: Fast and accurate filtering of ribosomal rnas in metatranscriptomic data. Bioinformatics. 2012;28:3211–17

30. Dobin A, Davis CA, Schlesinger F et al. Star: Ultrafast universal rna-seq aligner. Bioinformatics. 2013;29:15–21

31. Patro R, Duggal G, Love MI et al. Salmon provides fast and bias-aware quantification of transcript expression. Nat Methods. 2017;14:417–19

32. Liao Y, Smyth GK, Shi W. Featurecounts: An efficient general purpose program for assigning sequence reads to genomic features. Bioinformatics. 2014;30:923–30

33. Di Tommaso P, Chatzou M, Floden EW et al. Nextflow enables reproducible computational workflows. Nat Biotechnol. 2017;35:316–19

34. Wood DE, Lu J, Langmead B. Improved metagenomic analysis with kraken 2. Genome Biol. 2019;20:1–13

35. Lu J, Breitwieser FP, Thielen P et al. Bracken: Estimating species abundance in metagenomics data. PeerJ Computer Science. 2017;3:e104

36. Oksanen J, Blanchet FG, Kindt R et al. Package ‘vegan’. Community ecology package, version. 2013;2:1–295

37. Love MI, Huber W, Anders S. Moderated estimation of fold change and dispersion for rna-seq data with deseq2. Genome Biol. 2014;15:1–21

38. Cantalapiedra CP, Hernández-Plaza A, Letunic I et al. Eggnog-mapper v2: Functional annotation, orthology assignments, and domain prediction at the metagenomic scale. Molecular biology and evolution. 2021;38:5825–29

39. Shi Z, Campanaro S, Usman M et al. Genome-centric metatranscriptomics analysis reveals the role of hydrochar in anaerobic digestion of waste activated sludge. Environ Sci Technol. 2021;55:8351–61

40. Wallrabenstein C, Schink B. Evidence of reversed electron transport in syntrophic butyrate or benzoate oxidation by syntrophomonas wolfei and syntrophus buswellii. Arch Microbiol. 1994;162:136–42

41. McInerney MJ, Rohlin L, Mouttaki H et al. The genome of syntrophus aciditrophicus: Life at the thermodynamic limit of microbial growth. Proceedings of the National Academy of Sciences. 2007;104:7600–05

42. Hao L, Michaelsen TY, Singleton CM et al. Novel syntrophic bacteria in full-scale anaerobic digesters revealed by genome-centric metatranscriptomics. The ISME journal. 2020;14:906–18

43. He C, Liu T, Ou H et al. Coupling granular activated carbon and exogenous hydrogen to enhance anaerobic digestion of phenol via predominant syntrophic acetate oxidation and hydrogenotrophic methanogenesis pathway. Bioresour Technol. 2021;323:124576

44. Baena S, Fardeau M-L, Labat M et al. Aminobacterium mobile sp. Nov., a new anaerobic amino-acid-degrading bacterium. International journal of systematic and evolutionary microbiology. 2000;50:259–64

45. Mei R, Nobu MK, Narihiro T et al. Metagenomic and metatranscriptomic analyses revealed uncultured bacteroidales populations as the dominant proteolytic amino acid degraders in anaerobic digesters. Front Microbiol. 2020;11:593006

46. Jung S, Kim M, Lee J et al. Effect of magnetite supplementation on mesophilic anaerobic digestion of phenol and benzoate: Methane production rate and microbial communities. Bioresour Technol. 2022;350:126943

47. Kim M, Jung S, Kang S et al. Magnetite particles accelerate methanogenic degradation of highly concentrated acetic acid in anaerobic digestion process. Environ Res. 2024;255:119132

48. Xia Y, Wang Y, Wang Y et al. Cellular adhesiveness and cellulolytic capacity in anaerolineae revealed by omics-based genome interpretation. Biotechnol Biofuels. 2016;9:1–13

49. Wang Z, Zhang C, Watson J et al. Adsorption or direct interspecies electron transfer? A comprehensive investigation of the role of biochar in anaerobic digestion of hydrothermal liquefaction aqueous phase. Chem Eng J. 2022;435:135078

50. Nie E, He P-j, Duan H et al. Microbial and functional succession during anaerobic digestion along a fine-scale temperature gradient of 26–65° c. ACS Sustainable Chemistry & Engineering. 2021;9:15935–45

51. Zhang G, Shi Y, Chen W et al. Methane production from waste activated sludge by combining calcium peroxide pretreatment with zero valent iron bio-enhancement: Performance and mechanisms. Journal of Cleaner Production. 2021;320:128773

52. Walker CB, Redding-Johanson AM, Baidoo EE et al. Functional responses of methanogenic archaea to syntrophic growth. The ISME journal. 2012;6:2045–55

53. Mills DJ, Vitt S, Strauss M et al. De novo modeling of the f420-reducing [nife]-hydrogenase from a methanogenic archaeon by cryo-electron microscopy. Elife. 2013;2:e00218

54. Gao T, Xia L, Zhang H et al. Fe0-dependent carbon dioxide reduction to methane via diverse electron transfer pathway in methanogenic community. Cell Reports Sustainability. 2024;1

55. Carr SA, Schubotz F, Dunbar RB et al. Acetoclastic methanosaeta are dominant methanogens in organic-rich antarctic marine sediments. The ISME Journal. 2018;12:330–42

56. Yan J, Cheng R, Lin X et al. Overexpression of acetyl-coa synthetase increased the biomass and fatty acid proportion in microalga schizochytrium. Applied microbiology and biotechnology. 2013;97:1933–39

57. Adam PS, Borrel G, Gribaldo S. Evolutionary history of carbon monoxide dehydrogenase/acetyl-coa synthase, one of the oldest enzymatic complexes. Proceedings of the National Academy of Sciences. 2018;115:E1166–E73

58. Hori T, Sasaki D, Haruta S et al. Detection of active, potentially acetate-oxidizing syntrophs in an anaerobic digester by flux measurement and formyltetrahydrofolate synthetase (fthfs) expression profiling. Microbiology. 2011;157:1980–89

59. Kato S, Kosaka T, Watanabe K. Substrate-dependent transcriptomic shifts in pelotomaculum thermopropionicum grown in syntrophic co-culture with methanothermobacter thermautotrophicus. Microb Biotechnol. 2009;2:575–84

60. Singh A, Schnürer A, Westerholm M. Enrichment and description of novel bacteria performing syntrophic propionate oxidation at high ammonia level. Environ Microbiol. 2021;23:1620–37

61. Bray MS, Wu J, Padilla CC et al. Phylogenetic and structural diversity of aromatically dense pili from environmental metagenomes. Environ Microbiol Rep. 2020;12:49–57

62. Mandlik A, Swierczynski A, Das A et al. Pili in gram-positive bacteria: Assembly, involvement in colonization and biofilm development. Trends Microbiol. 2008;16:33–40

63. Nguyen Y, Sugiman-Marangos S, Harvey H et al. Pseudomonas aeruginosa minor pilins prime type iva pilus assembly and promote surface display of the pily1 adhesin. J Biol Chem. 2015;290:601–11

64. Beckett CS, Loughman JA, Karberg KA et al. Four genes are required for the system ii cytochrome c biogenesis pathway in bordetella pertussis, a unique bacterial model. Mol Microbiol. 2000;38:465–81

65. Schiött T, Throne-Holst M, Hederstedt L. Bacillus subtilis ccda-defective mutants are blocked in a late step of cytochrome c biogenesis. J Bacteriol. 1997;179:4523–29

66. Kranz RG, Richard-Fogal C, Taylor J-S et al. Cytochrome c biogenesis: Mechanisms for covalent modifications and trafficking of heme and for heme-iron redox control. Microbiology and molecular biology reviews. 2009;73:510–28

67. Simon J, Gross R, Einsle O et al. A napc/nirt-type cytochrome c (nrfh) is the mediator between the quinone pool and the cytochrome c nitrite reductase of wolinella succinogenes. Mol Microbiol. 2000;35:686–96

68. Simon J, Pisa R, Stein T et al. The tetraheme cytochrome c nrfh is required to anchor the cytochrome c nitrite reductase (nrfa) in the membrane of wolinella succinogenes. Eur J Biochem. 2001;268:5776–82

69. Leang C, Coppi M, Lovley D. Omcb, ac-type polyheme cytochrome, involved in fe (iii) reduction in geobacter sulfurreducens. J Bacteriol. 2003;185:2096–103

70. Qian X, Reguera G, Mester T et al. Evidence that omcb and ompb of geobacter sulfurreducens are outer membrane surface proteins. FEMS Microbiol Lett. 2007;277:21–27

71. Lovley DR, Ueki T, Zhang T et al. Geobacter: The microbe electric’s physiology, ecology, and practical applications. Adv Microb Physiol. 2011;59:1–100

72. Melnyk RA, Clark IC, Liao A et al. Transposon and deletion mutagenesis of genes involved in perchlorate reduction in azospira suillum ps. MBio. 2014;5:10.1128/mbio.00769-13

73. Bender KS, Shang C, Chakraborty R et al. Identification, characterization, and classification of genes encoding perchlorate reductase. J Bacteriol. 2005;187:5090–96

74. Dolfing J. Thermodynamic constraints on syntrophic acetate oxidation. Applied and Environmental Microbiology. 2014;80:1539–41

75. Kato S, Hashimoto K, Watanabe K. Microbial interspecies electron transfer via electric currents through conductive minerals. Proceedings of the National Academy of Sciences. 2012;109:10042–46

76. Nielsen LP, Risgaard-Petersen N, Fossing H et al. Electric currents couple spatially separated biogeochemical processes in marine sediment. Nature. 2010;463:1071–74

77. Conrad R, Klose M. Stable carbon isotope discrimination in rice field soil during acetate turnover by syntrophic acetate oxidation or acetoclastic methanogenesis. Geochim Cosmochim Acta. 2011;75:1531–39

78. Keller A, Schink B, Müller N. Energy-conserving enzyme systems active during syntrophic acetate oxidation in the thermophilic bacterium thermacetogenium phaeum. Front Microbiol. 2019;10:2785

