## Supplementary Information for "Electroactive Pathway Activation by Zero-Valent Iron Promotes Syntrophic Acetate Oxidation and DIET in Low-Temperature Anaerobic Digestion"

**Supplementary Methods**

3.1 Sample preparation from ZVI enhanced anaerobic digestor of waste activated sludge

3.1.1 Reactor performance

Table S1 Average performance of long-term anaerobic digesters at 20 ℃ steady-state with ZVI@SiO_2_ and ZVI addition

| Reactor at 20 ℃ |  | Control  1 | Control  2 |  | ZVI@SiO_2_  1 & 2 | ZVI@SiO_2_  3 & 4 |  | ZVI  1 & 2 | ZVI  3 & 4 |
| --- | --- | --- | --- | --- | --- | --- | --- | --- | --- |
| pH |  | 7.0 ± 0.0 | 7.1 ± 0.1 |  | 7.0 ± 0.3 | 7.1 ± 0.2 |  | 7.0 ± 0.2 | 6.9 ± 0.1 |
| sCODout (mg/L) |  | 550 ± 23 | 564 ± 33 |  | 570 ± 40 | 574 ± 48 |  | 467 ± 18 | 503 ± 15 |
| Biogas production (mL/day) |  | 31 ± 1 | 32 ± 5 |  | 32 ± 4 | 32 ± 2 |  | 43 ± 2 | 38 ± 1 |
| CH_4_% |  | 74 ± 1 | 74 ± 3 |  | 74 ± 2 | 77 ± 1 |  | 74 ± 2 | 76 ± 1 |
| SMPvss,in |  | 142 ± 6 | 145 ± 14 |  | 143 ± 13 | 143 ± 5 |  | 189 ± 12 | 175 ± 10 |
| (mL-CH_4_/g-VSS,in) |  |  |  |  |  |  |  |  |  |
| SMPvss,des |  | 376 ± 13 | 383 ± 21 |  | 382 ± 21 | 381 ± 8 |  | 482 ± 18 | 448 ± 15 |
| (mL-CH_4_/g-VSS,des) |  |  |  |  |  |  |  |  |  |
| VSSout (g/L) |  | 5.1 ± 0.1 | 5.2 ± 0.0 |  | 5.1 ± 0.3 | 5.2 ± 0.8 |  | 4.9 ± 0.1 | 5.1 ± 0.2 |
| VSS destruction (%) | | 32 ± 1 | 33 ± 2 |  | 30 ± 1 | 33 ± 3 |  | 38 ± 2 | 35 ± 2 |
| VFAs (mgCOD/L) | | 58 ± 2 | 62 ± 3 |  | 57 ± 2 | 58 ± 4 |  | 14 ± 1 | 26 ± 2 |

Note: Control has no particle addition, ZVI@SiO_2_ and ZVI represent the added particles in reactors; number after each condition indicates the reactor number and/or replicate groups; sCOD_out_ = Soluble chemical oxygen demand; SMPvss,in = Specific methane production using initial VSS; mL-CH_4_ = Volume of methane; g-VSS,in = Mass of volatile suspended solid into the digester; SMPvss,des = Specific methane production using destroyed VSS; g-VSS,des = Mass of volatile suspended solid destroyed in the digester. Values are presented as mean ± standard deviation (SD). Standard deviation represents the variability across replicates and includes data from all measurements taken under steady-state conditions.

3.1.2 Sample preparation

Bulk sludge and magnetically separated particle samples were collected from each 20 °C reactor for nucleic acid extraction. In ZVI- and ZVI@SiO_2_-added reactors, magnetic separation was used to isolate particles with biofilm from the bulk sludge. Particles were washed three times with deionized water and biofilms were mechanically exfoliated using a Precellys®24 tissue homogenizer (Bertin Technologies, France).

3.2 Metagenomic Sequencing and MAG Reconstruction

3.2.1 DNA and RNA extraction

Total RNA was extracted from both the bulk sludge and particle biofilm samples using the RNeasy PowerSoil Total RNA Kit (Qiagen, USA), and co-extracted DNA was subsequently isolated using the RNeasy PowerSoil DNA Elution Kit (Qiagen, USA).

3.2.2 DNA library preparation and Nanopore Sequencing

Genomic DNA was quantified using a Qubit fluorometer (Thermo Fisher Scientific, USA). Library preparation was performed using the Nanopore Ligation Library Kit V14 (SQK-LSK-114, Oxford Nanopore Technologies) with 1 μg DNA input per sample, following the manufacturer's protocolto prepare final library in 12 μL EB buffer (Oxford Nanopore Technologies). Subsequently, 11 μL of the pooled library was ligated to 1 μL of Rapid Adapter and loaded onto a primed PromethION R10.4.1 flow cell. Whole-genome long-read sequencing was conducted on a PromethION P24 and P2 Solo system with live base-calling in HAC mode v4.3.0[1].

3.2.3 Base calling, assembly and binning

Base calling was carried out using Dorado v 0.7.3 with the dna_r10.4.1_e8.2_400bps_sup model v5.0.0 with adapter trimming enabled, and Q-score ≥ 10[2]. De novo assembly was conducted using Flye v2.9[3] with the --meta flag. Assembly statistics, including N50, total contig length, and maximum contig size, were evaluated using QUAST v5.2.0. Contigs ≥2,500 bp were used for binning with GraphMB v0.1.2[4], a graph-based binning algorithm, incorporating contig coverage and the Flye assembly graph. MAG completeness and contamination were assessed using CheckM2 v1.1.0[5]. High-quality MAGs were defined following MAG criteria: ≥90% completeness and ≤5% contamination. Medium-quality MAGs met the thresholds of ≥70% completeness and ≤10% contamination.

3.2.4 Functional annotation and reference construction

The MAGs were annotated using Prokka 1.14.5[6] with the bacteria or archaea database. Annotated CDS and contigs were labeled with MAG IDs and compiled into MAG reference database for further metatranscriptomic mapping. The predicted protein was further annotated with Kyoto Encyclopedia of Genes and Genome (KEGG) orthologous group ids (KO) for ensuing metabolic pathway analysis.

3.2.5 Phylogenetic tree of the genomes.

MAG taxonomic classification and multiple sequence alignments of 120 bacterial and 53 archaeal single-copy marker genes were generated using GTDB-Tk v2.4.0[7] with associated reference database following the default parameters. Alignments were refined using MAFFT v7.471[8], and maximum-likelihood phylogenetic trees were constructed using FastTree v2.1[9]. Tree visualization and annotation were performed using iTOL v6[10].

3.3 Metatranscriptomic sequencing and analyses

3.3.1 RNA purification, rRNA depletion, and library preparation

DNase treatment of RNA extracts was performed using the DNase Max Kit (Qiagen), followed by purification with AMPure XP magnetic beads. Purified samples had DNA/RNA ratios < 0.05. RNA quality and integrity were assessed using the Agilent 4200 TapeStation with RNA ScreenTape, and concentrations were determined using the Qubit RNA HS Assay Kit. Bacterial rRNA was removed using the NEBNext® Bacteria rRNA Depletion Kit (NEB #E7850). Resulting mRNA was quality-checked and used to construct cDNA libraries using the TruSeq Stranded mRNA Library Prep Kit. Libraries were sequenced on an Illumina NovaSeq platform using the NEBNext Ultra II Directional RNA Library Prep Kit for Illumina (NEB #E7760, NEB #E7765) with Unique Dual Index UMI Adaptors RNA Set 1 (NEB #E7416S/L).

3.3.2 rRNA read filtering

Ribosomal RNA reads were filtered from the trimmed RNA-seq data using SortMeRNA 4.3.7[11]with clustered rRNA reference database from SILVA and Rfam that includes bacterial 16S rRNA (at 90% identity), 5S and 5.8S rRNA seeds, and other rRNA genes clustered at 95%. Reads that did not align to the rRNA databases were retained as mRNA reads for downstream analysis.

3.4 Taxonomic and functional profiling

3.4.1 Annotation of electroactive type IV pili gene

To evaluate whether type IV pili genes (*pil*A) encoded electroactive subunits, predicted *pil*A protein sequences from MAGs were subjected to BLASTp analysis using the *Geobacter sulfurreducens* pilA protein sequence as the query. Electroactive PilA proteins were identified based on the following criteria: (1) BLASTp alignment showing phylogenetic proximity to the query with a bit score greater than 65; (2) aromatic amino acid content exceeding 9.0%; (3) maximum spacing between aromatic residues less than 22 amino acids; and (4) presence of aromatic residues at key conserved positions—residues 1, 24, 27, 50 and/or 51, and 32 and/or 57.

3.4.2 Annotation of multiheme cytochrome

To identify multiheme c-type cytochromes (MHCs) from metagenome-assembled genomes (MAGs), protein-coding sequences were first predicted using Prodigal. The resulting amino acid sequences were scanned for c-type cytochrome motifs using HMMER (v3.3.2) with the Pfam profile PF00034 (Cytochrome c family). Additionally, sequences were screened for the canonical CXXCH heme-binding motif using custom regular expressions. Proteins containing three or more CXXCH motifs were classified as MHCs. To infer potential functions, representative MHC sequences were aligned with cytochromes of known function using MAFFT, and phylogenetic trees were constructed with FastTree v2.1. Functional annotation was then assigned by clustering sequences based on phylogenetic distance to well-characterized reference cytochromes involved in extracellular electron transfer and syntrophic metabolism. The abundance and distribution of MHCs were subsequently analyzed across taxonomic groups or experimental conditions to explore their ecological and functional significance.

**Supplementary Results**

4.1 Enrichment and functional roles of taxa on conductive particles

Table S2 Summary of metagenomic and metatranscriptomic sequencing metadata, throughput, and NCBI accessions

| **Sample** | **Reactor at 20 °C**  **And sample location** | **Sample location** | **Sequence Type** | **Sequencing Throughput (Gbp)** | **NCBI Accession** |
| --- | --- | --- | --- | --- | --- |
| DNA1 | Combined samples from all below reactors | both locations | Oxford Nanopore | 197.42 | PRJNA  1506759 |
| RNA1 | ZVI@SIiO_2_ 1 & 2 | Bulk sludge | Illumina Novaseq | 20.75 |  |
| RNA2 | ZVI@SIiO_2_ 3 & 4 | Bulk sludge | Illumina Novaseq | 30.28 |  |
| RNA3 | ZVI 1 & 2 | Bulk sludge | Illumina Novaseq | 12.94 |  |
| RNA4 | ZVI 3 & 4 | Bulk sludge | Illumina Novaseq | 21.04 |  |
| RNA5 | Control 1 | Bulk sludge | Illumina Novaseq | 23.14 |  |
| RNA6 | Control 2 | Bulk sludge | Illumina Novaseq | 15.10 |  |
| RNA7 | ZVI@SIiO_2_ 1 & 2 | Particle biofilm | Illumina Novaseq | 4.91 |  |
| RNA8 | ZVI@SIiO_2_ 3 & 4 | Particle biofilm | Illumina Novaseq | 7.48 |  |
| RNA9 | ZVI 1 & 2 | Particle biofilm | Illumina Novaseq | 7.25 |  |
| RNA10 | ZVI 3 & 4 | Particle biofilm | Illumina Novaseq | 8.09 |  |

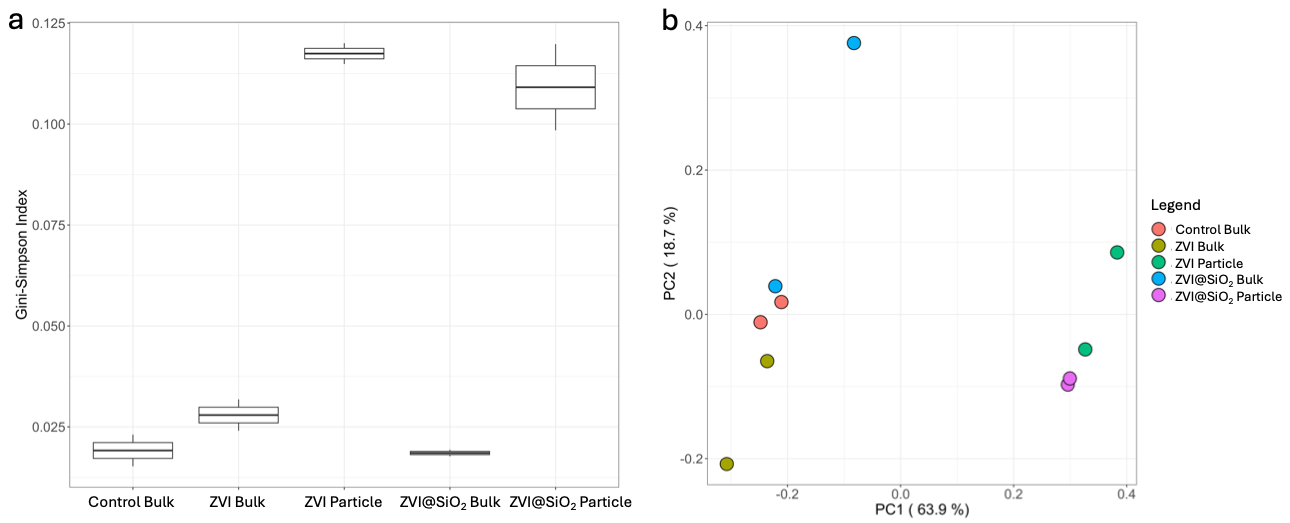

Figure S1 Microbial diversity based on species-level transcript abundance a) Alpha-diversity: second-order Gini-Simpson index; b) beta-diversity: principal coordinate analysis (PCoA). PCoA was computed using Bray-Curtis dissimilarities.

4.2 Gene-centric and metabolic pathway comparison of different conditions

4.2.1 Differentially expressed genes

Pairwise comparisons of differentially expressed genes (DEGs) between bacteria and archaea across treatment conditions are shown in Figure S1. Each panel displays the percentage of significantly up- and downregulated genes. Among bacterial comparisons, gene expression shifts varied by condition. In most cases, a higher proportion of genes were downregulated relative to the reference condition. An exception was observed in the comparison between ZVI and ZVI@SiO_2_ particle surface biofilms, where the percentage of upregulated genes (17.7%) exceeded that of downregulated genes (10.9%). This comparison also exhibited the highest proportion of upregulated genes among all bacterial comparisons. Similarly, the comparison between ZVI@SiO_2_ bulk sludge and control bulk sludge showed a greater proportion of upregulated genes than downregulated genes. For archaeal genes, most pairwise comparisons also showed a lower proportion of upregulated genes, except for those involving comparisons against ZVI@SiO_2_ bulk sludge, where the trend was reversed. When considering the total proportion of significantly differentially expressed genes (i.e., the sum percentage of up- and downregulated genes), comparisons involving particle-associated communities (both ZVI and ZVI@SiO_2_) versus any other condition consistently showed total differential expression percentages exceeding 25% for both bacteria and archaea. These results suggest that bacterial metabolic activity is enhanced at the ZVI particle surface, and the identified differentially expressed genes may play a critical role in driving the elevated syntrophic metabolism and methane yield observed in the system.

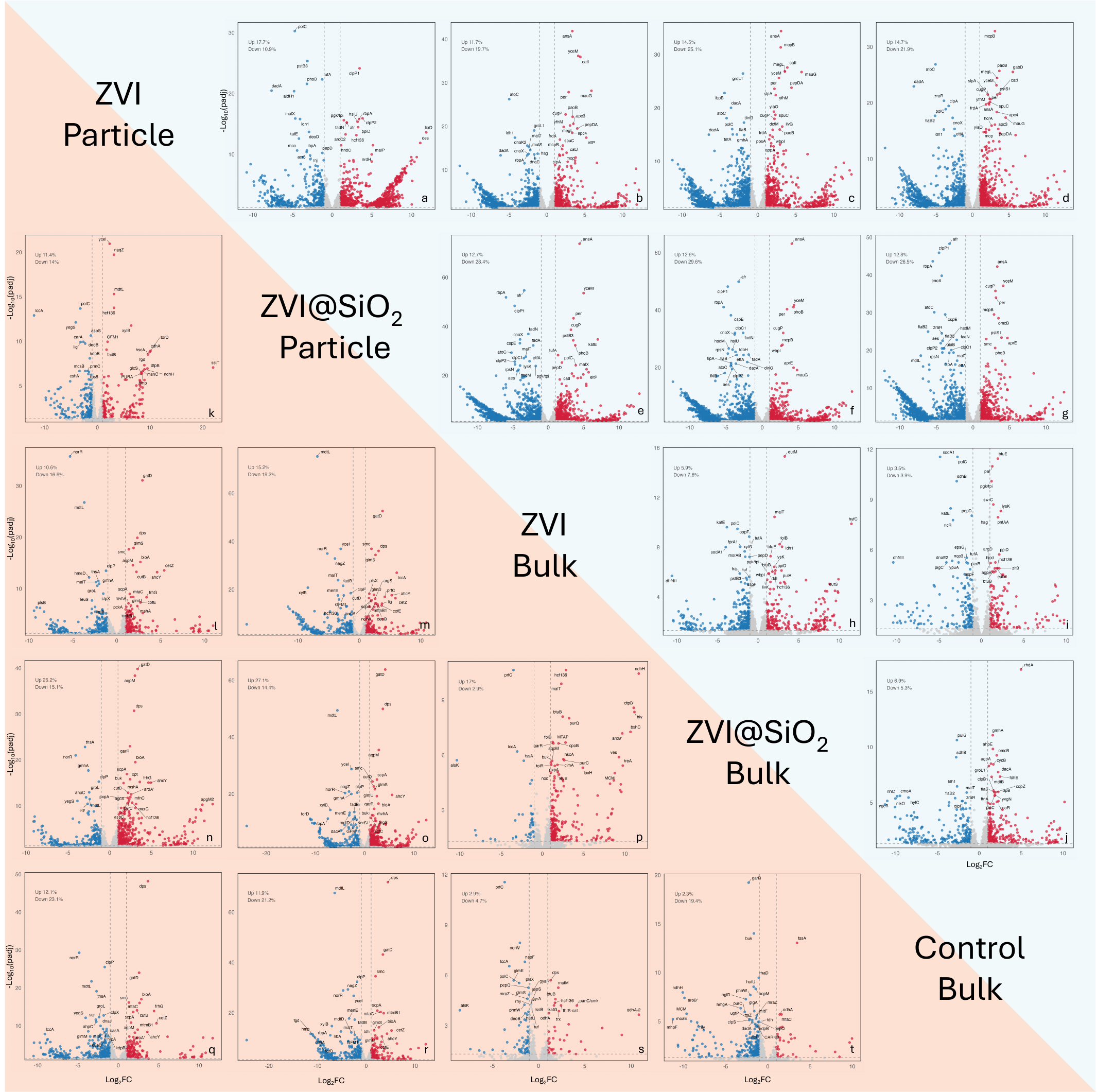

Figure S2 Volcano plots of differentially expressed genes (DEGs) from DESeq2 analysis.

Panels (a–j) represent bacterial genes, and panels (k–t) represent archaeal genes across matched pairwise comparisons: ZVI particle biofilm vs. ZVI@SiO2 particle biofilm (a, k); ZVI particle biofilm vs. ZVI bulk sludge (b, l); ZVI particle biofilm vs. ZVI@SiO2 bulk sludge (c, n); ZVI particle biofilm vs. control bulk sludge (d, q); ZVI@SiO2 particle biofilm vs. ZVI bulk sludge (e, m); ZVI@SiO2 particle biofilm vs. ZVI@SiO2 bulk sludge (f, o); ZVI@SiO2 particle biofilm vs. control bulk sludge (g, r); ZVI bulk sludge vs. ZVI@SiO2 bulk sludge (h, p); ZVI bulk sludge vs. control bulk sludge (i, s); ZVI@SiO2 bulk sludge vs. control bulk sludge (j, t). Significance was determined using a two-sided Wald test, with log2 fold change on the x-axis and –log10 (adjusted P) on the y-axis. Genes with padj < 0.05 and |log2FC| > 1 were considered significant: upregulated genes (log2FC > 1) are shown in red, downregulated genes (log2FC < –1) in blue, and non-significant genes in gray. The top 30 significant genes per plot are annotated. Percentages of up- and downregulated genes relative to total detected genes are shown in each panel.

4.2.2 Pathway enrichment

KEGG level 2 and level 3 pathway enrichments from each pairwise comparison are presented in Figure S2. At level 2, six pathway categories—amino acid metabolism, carbohydrate metabolism, glycan biosynthesis and metabolism, nucleotide metabolism, translation, and global and overview maps—were consistently enriched across all 10 comparisons. Cellular community–prokaryotes and energy metabolism were enriched in nine comparisons, excluding the comparison between ZVI@SiO_2_ particle biofilm and control bulk sludge. In contrast, membrane transport and signal transduction were enriched only in four comparisons: ZVI bulk sludge vs. control bulk sludge, ZVI bulk sludge vs. ZVI@SiO_2_ bulk sludge, ZVI particle biofilm vs. ZVI@SiO_2_ bulk sludge, and ZVI particle biofilm vs. ZVI@SiO_2_ particle biofilm.

At KEGG level 3, all 27 enriched pathways appeared in only three pairwise comparisons: ZVI bulk sludge vs. ZVI@SiO_2_ bulk sludge, ZVI particle biofilm vs. ZVI@SiO_2_ bulk sludge, and ZVI particle biofilm vs. ZVI@SiO_2_ particle biofilm. These findings indicate that both bulk and biofilm samples from ZVI-amended reactors exhibited broader functional enrichment than other conditions. Notably, methane metabolism was enriched in comparisons involving ZVI bulk sludge, ZVI particle biofilm, and ZVI@SiO_2_ particle biofilm, suggesting its association with enhanced methanogenic potential in conductive material added and particle surface conditions.

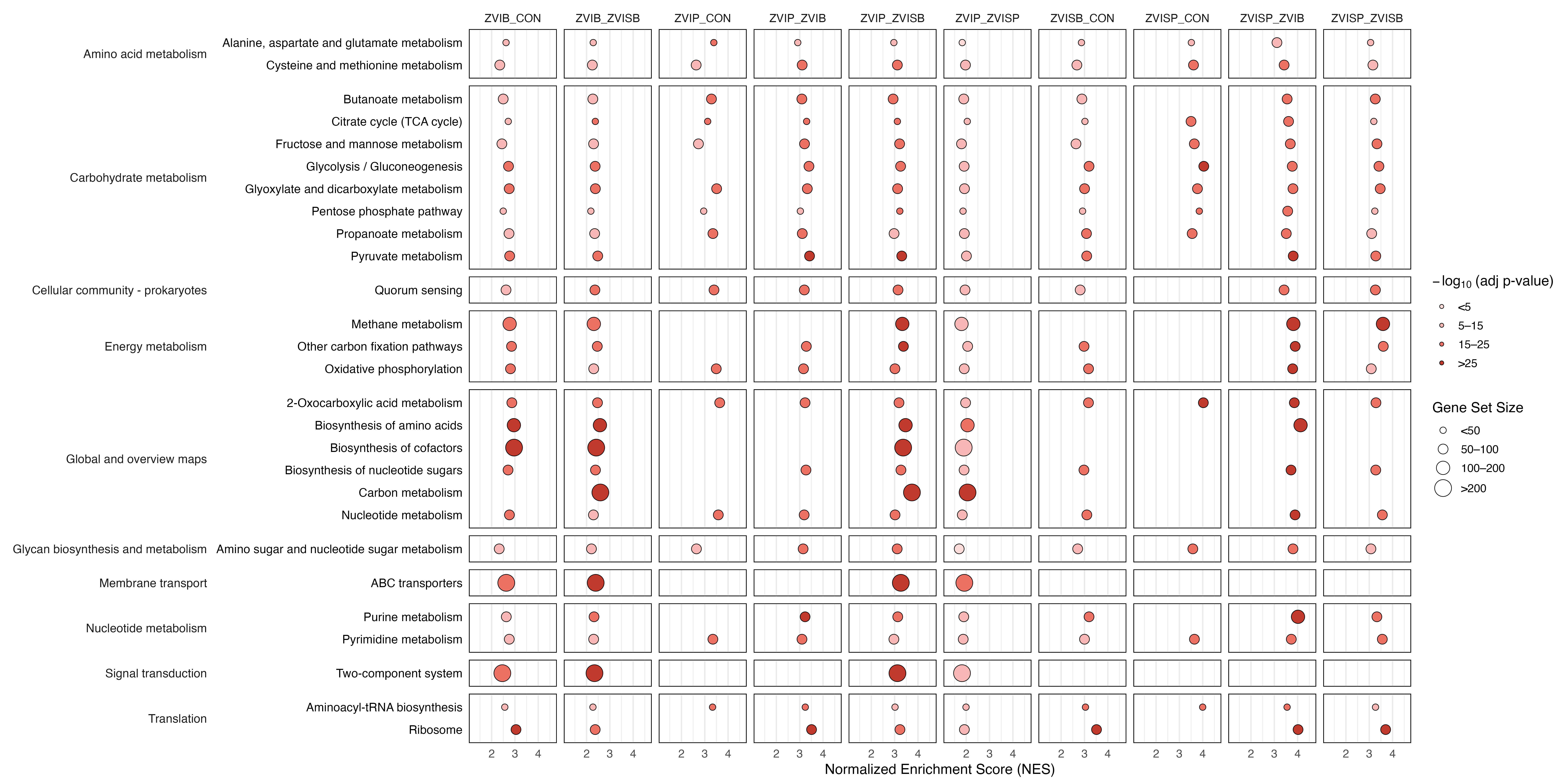

Figure S3 KEGG pathway enrichment bubble plots based on differentially expressed genes from pairwise comparisons.

The top 10 enriched KEGG level 3 pathways from each comparison were selected, yielding 27 unique pathways, which are grouped by their corresponding level 2 categories. Each level 3 pathway was derived from KO gene sets in DESeq2 comparisons. The -log_10_ adjusted P-value is indicated by the intensity of red shading; circle size reflects the number of KOs in each pathway. The x-axis shows the normalized enrichment score (NES). Abbreviations: CON = Control bulk sludge; ZVIB = ZVI bulk sludge; ZVISB = ZVI@SiO_2_ bulk sludge; ZVIP = ZVI particle biofilm; ZVISP = ZVI@SiO_2_ particle biofilm.

4.3 Methanogenesis pathways activity and gene expression across conditions and MAGs

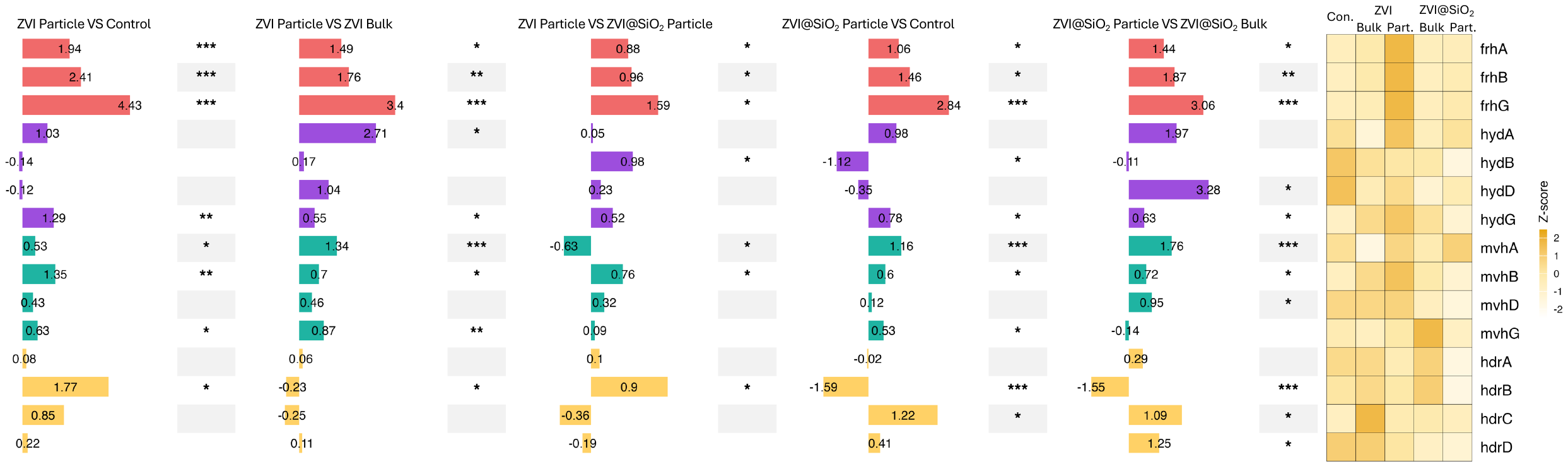

Figure S4 Key hydrogenase in methanogenesis of their relative encoded gene abundance and differential expression profiles.

Frh F_420_-reducing hydrogenase, Hyd [FeFe]-hydrogenase, Mvh F_420_-nonreducing [NiFe]-hydrogenase, Hdr heterodisulfide reductase. Values represent duplicates. Asterisks indicate statistical significance: p ≤ 0.05 (*), p ≤ 0.01 (**), p ≤ 0.001 (***).

4.5 Extracellular electron transfer mechanisms: electroactive pili and multiheme c-type cytochrome

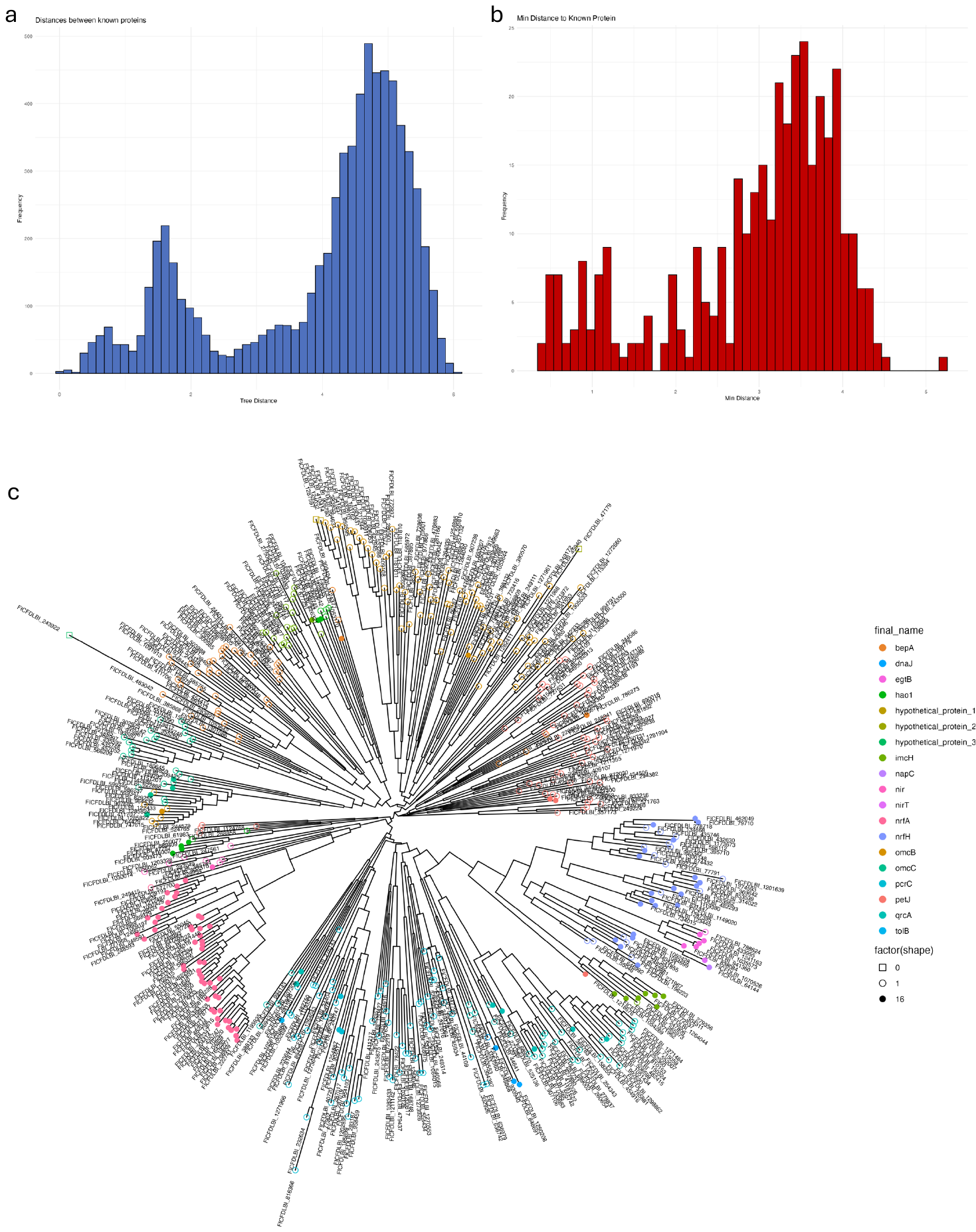

Figure S5 Clustering and annotation of multiheme cytochrome proteins. a) Phylogenetic distance matrix among Prokka-annotated multiheme cytochrome proteins. b) Minimum phylogenetic distances between each Prokka-annotated multiheme cytochrome protein. c) Phylogenetic tree of hypothetical proteins identified as potential multiheme cytochromes and their functional annotation.

Hypothetical proteins were annotated based on their phylogenetic distance (<4.2) to the closest known multiheme cytochrome protein. Hypothetical proteins labeled 1, 2, and 3 represent sequences lacking a close match (distance ≥4.2) to any annotated reference.

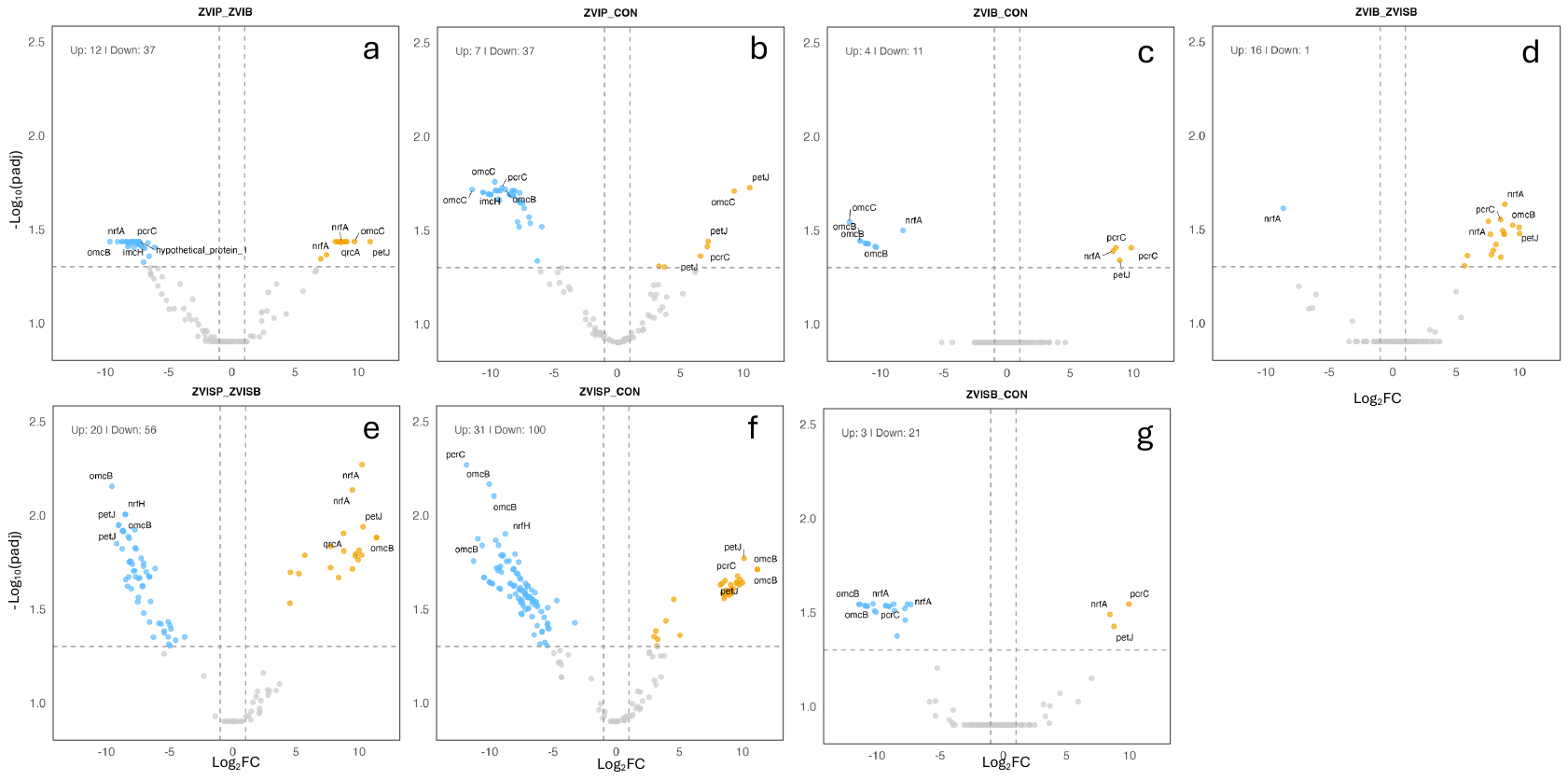

Figure S6 Volcano plots of differentially expressed genes (DEGs) of multiheme cytochrome from DESeq2 analysis.

Pairwise comparisons: a) ZVI particle biofilm vs. ZVI bulk sludge; b) ZVI particle biofilm vs. control bulk sludge; c) ZVI bulk sludge vs. control bulk sludge; d) ZVI bulk sludge vs. ZVI@SiO2 bulk sludge; e) ZVI@SiO2 particle biofilm vs. ZVI@SiO2 bulk sludge; f) ZVI@SiO2 particle biofilm vs. control bulk sludge; g) ZVI@SiO2 bulk sludge vs. control bulk sludge. Significance was determined using a two-sided Wald test, with log2 fold change on the x-axis and –log10 (adjusted P) on the y-axis. Genes with padj < 0.05 and |log2FC| > 1 were considered significant: upregulated genes (log2FC > 1) are shown in yellow, downregulated genes (log2FC < –1) in blue, and non-significant genes in gray. The top 5 significant up- and downregulated genes per plot are annotated. Percentages of up- and downregulated genes relative to total detected genes are shown in each panel.

4.6 SAO-associated DIET mediated by multiheme cytochromes on ZVI surface

Table S3 odds ratio of all condition pairwise comparison comparing between multiheme cytochrome and syntrophic metabolisms

|  | SAO | | SPO | | SBO | |
| --- | --- | --- | --- | --- | --- | --- |
|  | Odds ratio (IC 95%) | p-value | Odds ratio (IC 95%) | p-value | Odds ratio (IC 95%) | p-value |
| ZVIP vs. CON |  |  | 1.24 (0.11, 14.06) | 1 |  |  |
| ZVIP vs. ZVIB |  |  | 0.92 (0.22, 3.74) | 1 |  |  |
| ZVIP vs. ZVISP | 7.38 (1.33, 41.04) | 0.038 | 2.63 (0.47, 14.53) | 0.254 | 5.17 (0.24, 114.05) | 0.262 |
| ZVISP vs. CON |  |  | 1.00 (0.27, 3.65) | 1 |  |  |
| ZVISP vs. ZVISB |  |  | 2.04 (0.61, 6.82) | 0.357 | 1.81 (0.06, 51.97) | 1 |
| ZVIB vs. CON |  |  | 1.04 (0.16, 12.06) | 1 |  |  |
| ZVIB vs. ZVISB |  |  | 1.36 (0.32, 5.76) | 0.704 |  |  |
| ZVISB vs. CON |  |  | 7.06 (0.28, 176.07) | 1 |  |  |

Note: ZVIP = ZVI particle surface, ZVISP = ZVI@SiO_2_ particle surface, ZVIB = ZVI bulk sludge, ZVISB = ZVI@SiO2 bulk sludge, CON = control bulk sludge.

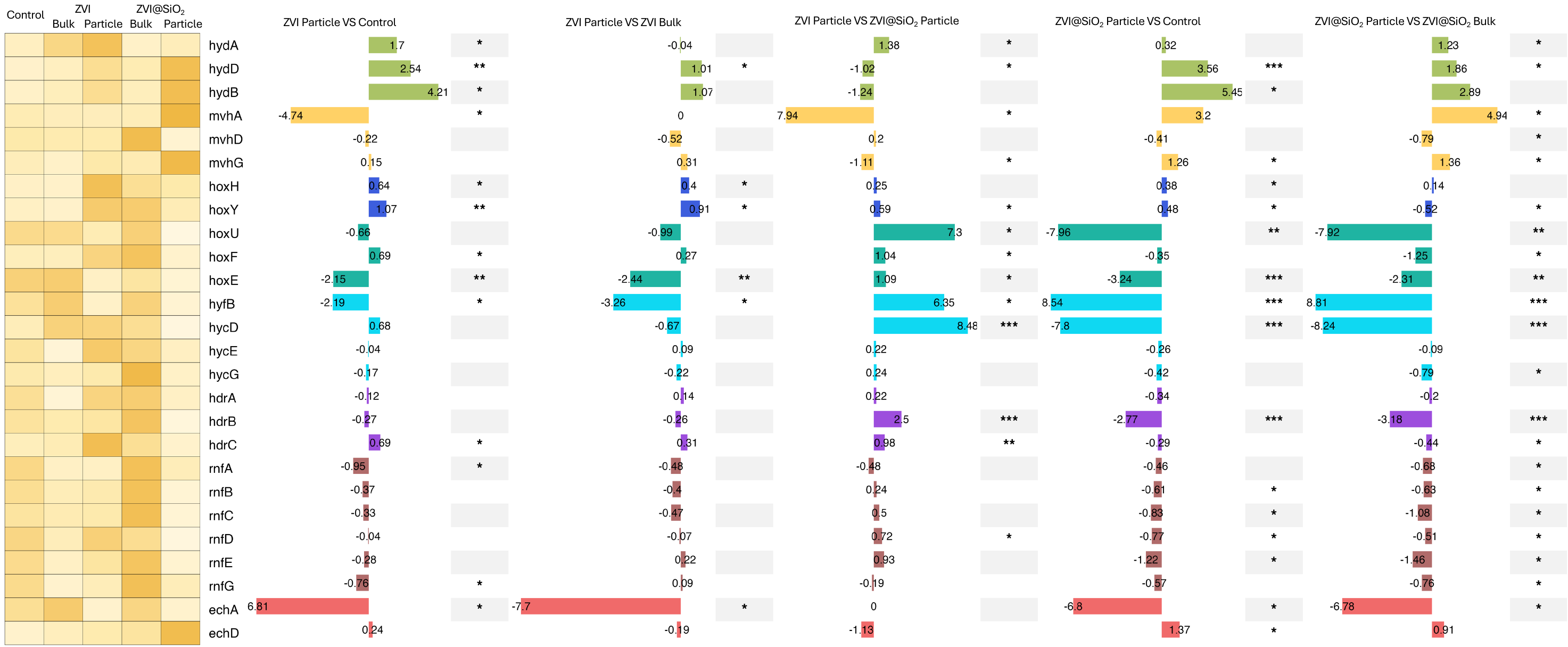

Figure S7 Key hydrogenase in bacteria of their relative encoded gene abundance and differential expression profiles.

Frh F420-reducing hydrogenase, Hyd [FeFe]-hydrogenase, Mvh F420-nonreducing [NiFe]-hydrogenase, Hox Bidirectional [NiFe]-hydrogenase, Hyf Hydrogenase-4 complex, Hyc Hydrogenase-3 complex, Hdr Heterodisulfide reductase, Rnf Ferredoxin:NAD⁺ oxidoreductase complex, Ech Energy-conserving hydrogenase. Values represent duplicates. Asterisks indicate statistical significance: p ≤ 0.05 (*), p ≤ 0.01 (**), p ≤ 0.001 (***).

**Reference**

1.	Qin C, Lypaczewski P, Sayeed MA *et al.* Vibrio cholerae lineage and pangenome diversity vary geographically across bangladesh over 1 year. *Microbial Genomics*. 2025;**11**:001437

2.	Qin C, Lypaczewski P, Sayeed MA *et al.* <em>vibrio cholerae</em> lineage and pangenome diversity varies geographically across bangladesh over one year. *bioRxiv*. 2024:2024.11.12.623281 <https://doi.org/10.1101/2024.11.12.623281>

3.	Kolmogorov M, Bickhart DM, Behsaz B *et al.* Metaflye: Scalable long-read metagenome assembly using repeat graphs. *Nature methods*. 2020;**17**:1103–10

4.	Lamurias A, Sereika M, Albertsen M *et al.* Metagenomic binning with assembly graph embeddings. *Bioinformatics*. 2022;**38**:4481–87

5.	Chklovski A, Parks DH, Woodcroft BJ *et al.* Checkm2: A rapid, scalable and accurate tool for assessing microbial genome quality using machine learning. *Nature methods*. 2023;**20**:1203–12

6.	Seemann T. Prokka: Rapid prokaryotic genome annotation. *Bioinformatics*. 2014;**30**:2068–69

7.	Parks DH, Chuvochina M, Rinke C *et al.* Gtdb: An ongoing census of bacterial and archaeal diversity through a phylogenetically consistent, rank normalized and complete genome-based taxonomy. *Nucleic acids research*. 2022;**50**:D785–D94

8.	Katoh K, Standley DM. Mafft multiple sequence alignment software version 7: Improvements in performance and usability. *Molecular biology and evolution*. 2013;**30**:772–80

9.	Price MN, Dehal PS, Arkin AP. Fasttree 2–approximately maximum-likelihood trees for large alignments. *PloS one*. 2010;**5**:e9490

10.	Letunic I, Bork P. Interactive tree of life (itol) v6: Recent updates to the phylogenetic tree display and annotation tool. *Nucleic acids research*. 2024;**52**:W78–W82

11.	Kopylova E, Noé L, Touzet H. Sortmerna: Fast and accurate filtering of ribosomal rnas in metatranscriptomic data. *Bioinformatics*. 2012;**28**:3211–17

1. Note on Section Numbering:

   This document follows the same section numbering as the main text to ensure clear and consistent cross-referencing. All supplementary information is organized according to the corresponding sections in the main text.

   For example, supplementary method related to Section 3.1 Sample preparation from ZVI enhanced anaerobic digestor of waste activated sludge in the main text are addressed under the same heading "3.1 Sample preparation from ZVI enhanced anaerobic digestor of waste activated sludge" in this document.
